# X-A balance sex-determining system in hemp and hop: investigation of recombination suppression and candidate X-linked genetic sex-determining factors

**DOI:** 10.64898/2026.12.21.775657

**Authors:** Yi Wang, Lu-Yao Li, Zhi-Ying Zhu, Ren-Gang Zhang, Elvira Hörandl, Zhi-Xiang Zhang, Yu-Lan Zhang, Shu-Fen Li, Wu-Jun Gao, Jie Ding, Deborah Charlesworth, Li He

**Affiliations:** College of Life Sciences, Henan Normal University, Xinxiang 453007, China; Key Laboratory of National Forestry and Grassland Administration on East China Plant Conservation and Utilization, Shanghai Chenshan Botanical Garden, Shanghai, 201602, China; Laboratory of Systematic Evolution and Biogeography of Woody Plants, School of Ecology and Nature Conservation, Beijing Forestry University, Beijing, 100091, China; Yunnan Key Laboratory for Integrative Conservation of Plant Species with Extremely Small Populations, Kunming Institute of Botany, Chinese Academy of Sciences, Kunming 650201, Yunnan, China; Department of Systematics, Biodiversity and Evolution of Plants (with Herbarium), University of Göttingen, Göttingen, 37073, Germany; Urban Horticulture Research and Extension Center, Shanghai Chenshan Botanical Garden, Shanghai 201602, China; Institute of Evolutionary Biology, School of Biological Sciences, University of Edinburgh, Edinburgh, EH9 3FL, UK

## Abstract

*Cannabis sativa* and *Humulus lupulus* are crops for which females are more valuable than males, and in which flowers are sexually dimorphic (female flowers of both species lack sepals). Their large, highly repetitive sex chromosomes are difficult to study, and, despite recent progress, it remains unclear whether evolutionary strata have evolved, and although candidate sex-determining genes have been reported, their roles remain debated. Using Hi-C and PacBio HiFi sequencing, we generated nearly gap-free phased assemblies for both species, including both sex chromosomes, and for the monoecious outgroup species *Trema cannabina* var. *dielsiana* (essential for distinguishing Y degeneration and gene loss from the X). We confirmed the previous conclusion that the *C. sativa* and *H. lupulus* sex chromosomes are largely homologous, and share an ancestral region spanning most of the X chromosome, whose Y counterpart is highly degenerated. Size differences between these Y- and X-linked regions probably reflect transposable element accumulation and Y deletions. We also confirm that new sex-linked regions may have evolved independently in the two species, and discuss this in relation to the evolution of suppressed Y chromosome recombination and the timescale of Y degeneration. We also re-evaluate the currently proposed candidate sex-determining factors. Our analyses suggest that, in hemp, the X-linked *TM8* homolog may act downstream of another unknown upstream “trigger” gene, to promote development of female flower parts and female secondary sexual characteristics.

## Introduction

Some species with genetic sex determination have X-autosome (X/A) balance systems: individuals with two copies of a X-linked “counting gene” triggering female development and preventing male development, while a single copy allows male development. Such systems occur in both animals and plants^1,2^, and their Y chromosomes do not carry Y male-determining genes. This situation may evolve after sex-determining genes initially evolve, if the genome region then evolves to become completely non-recombining. Loss of recombination allows the accumulation of deleterious mutations, in processes termed “genetic degeneration”^3^, and this may eventually lead to loss of genes from the Y^4,5^, potentially including the upstream trigger. In such species, candidate sex determining gene(s) must be sought on the X. In *Drosophila* and *C. elegans*, two animals with X/A-balance systems, the X-linked factors controlling downstream genes that initiate male or female development have been identified; these control the genes that carry out the developmental programme^2^. The *Drosophila* system may have evolved after its Y chromosome lost most of its genes, although a small number of male-fertility genes remain; the *C. elegans* system may have evolved after the Y chromosome was entirely lost^6^. Loss of XY recombination can evolve gradually, producing successive evolutionary strata with different degeneration levels^7,8^; in such cases, candidates for the upstream X-linked sex-determining genes should be sought in the oldest stratum, which has been fully sex-linked longest, rather than in younger strata. X/A systems in plants are not yet understood.

To advance understanding of the evolution of such a system, we focused on two dioecious crops in the family Cannabaceae, *Cannabis sativa* (termed hemp, for brevity) and *Humulus lupulus* var. *lupulus* (hop; henceforth *H. lupulus*), both of which have X/A sex determination systems involving an old-established homologous sex-linked region on chromosome 10^1,9–12^. In both species, females are of greater economic value than males. In *H. lupulus*, female inflorescences are used to provide bitterness, aroma compounds, and foam stability in beer brewing^13^. In *C. sativa*, female plants synthesize bioactive cannabinoids used in modern medicine, including tetrahydrocannabinol (THC) and cannabidiol (CBD)^14^, and have higher fibre yield in hemp-producing strains^15^. They share a flower sexual dimorphism: female flowers lack sepals, but male flowers have five green sepals. Species in their sister genus, *Trema*, are monoecious, and both sexes have sepals^16^ (Fig. 1a-b). Thus, the evolution of dioecy involved female-specific sepal loss.

**Figure 1:**
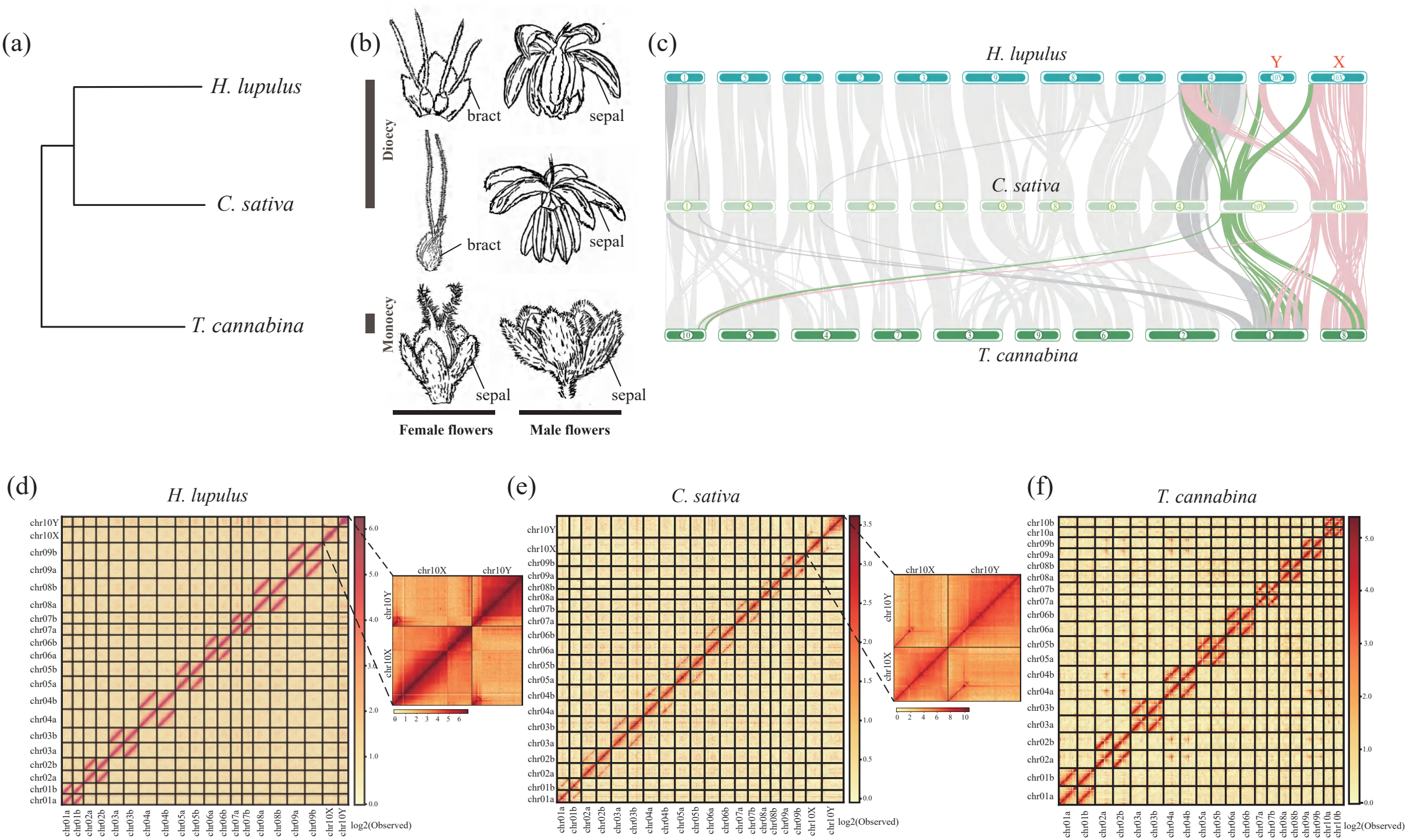
Relationships and genome assemblies of three Cannabaceae species, the two dioecious species, *C. sativa*, *H. lupulus* and the monoecious *T. cannabina*. (a) Phylogenetic relationships based on 9,199 orthologs present as single-copy genes in all three species. (b) Female and male flowers in the species corresponding to those in the phylogenetic tree on the left, showing the sepals and bracts. (c) Synteny analysis of the three species’ genomes. For *T. cannabina*, haplotype *a* was used. For the dioecious species, *H. lupulus* and *C. sativa*, we used haplotype *a* for the autosomes, and both the X and Y sequences of the sex chromosome 10. Chromosome numbers are in the middle of each bar. Syntenic regions of the sex chromosomes are in different colours, and the dark gray regions indicate blocks syntenic between a *C. sativa* and *H. lupulus* autosome and the left-hand arm of the *T. cannabina* chromosome 1, whose right-hand arm is homologous to the sex chromosomes of the dioecious species. (d-f) Genome-wide analysis of chromatin interactions for the three species based on Hi-C data, showing the two haplotypes for each chromosome.

Several recent genome sequencing studies of hop and hemp propose X-linked sex-determining candidates for genes that might function in their X/A system^17–22^, but it remains unclear how Y-X recombination stopped, whether evolutionary strata exist, the nature of their sex-determining genes, and how these evolved. We generated highly contiguous assemblies for both hemp and hops, and now add the first high-quality genome sequence of an outgroup species from their sister genus, *Trema cannabina* var. *dielsiana* (henceforth *T. cannabina*). An outgroup is needed to infer the ancestral states and evolutionary changes during sex chromosome evolution (Fig. 1a), including quantifying gene presence and absence in completely sex-linked regions (SLRs) that evolved at different times. Specifically, it allows us to distinguish Y degeneration from gains of genes by the X-linked regions, which is important for evaluating candidate genes for X feminization and sexual dimorphism in the dioecious species and/or new genes involved in femaleness-determination. We also discuss how the Cannabaceae X/A balance sex-determining system may have evolved, and relate our findings to how recombination between the Y and X may have been lost.

## Results

### Genome Assemblies

Our sequencing and analyses yielded genome assemblies for male *C. sativa* and *H. lupulus* individuals, and an individual from the monoecious sister species, *T. cannabina*, all with high genome coverage and high read mapping rates (Fig. 1c-f, Table S1, S2). The *T. cannabina* diploid genome assembly is about half the size of the *C. sativa* one, while the *H. lupulus* assembly is about three times larger. In all three species, most of the sequences assembled into 10 phased chromosomes, the mitochondrial (Mt) and chloroplast (Cp) genomes, and one unplaced scaffold (Fig. 1, Table 1, S3). Our hemp and hop assemblies are similar in total size to previous genomes^18,20^, validating their completeness. However, our hemp assembly has far fewer gaps (2–3 vs. hundreds) and unanchored scaffolds (1 vs. hundreds), while our hop assembly eliminates unanchored scaffolds entirely and shows improved contiguity (N50 > 253 Mb) over the earlier hop genome, with not only the sex chromosomes but also the autosomes phased (Table 1).

**Table 1:** **Comparison of the genome assemblies among different accessions of *C. sativa* and *H. lupulus***

|  | Total assembly size (Gb) | Scaffold N50 length (Mb) | Scaffold N90 length (Mb) | Gaps (including X or Y gaps) | GC content (%) | Complete BUSCOs (C %) | Unanchored scaffolds | Number of protein-coding genes | Genome source |
|---|---|---|---|---|---|---|---|---|---|
| *C. sativa* haplotype *a* (including X) | 0.78 | 83.34 | 67.60 | 2 (0) | 34.21 | 99.60 | 1 | 23,966 | this study |
| *C. sativa* haplotype b (including Y) | 0.78 | 80.40 | 64.87 | 3 (1) | 34.17 | 97.30 | 1 | 22,827 | this study |
| *C. sativa* AH3Ma (including X) | 0.77 | 76.48 | 54.14 | 466 (15) | 34.37 | 97.16 | 851 | 31,449 | Lynch et al., 2025 |
| *C. sativa* AH3Mb (including Y) | 0.78 | 76.40 | 55.16 | 392 (27) | 34.27 | 94.75 | 385 | 24,890 | Lynch et al., 2025 |
| *C. sativa* BCMa (including X) | 0.77 | 75.80 | 54.79 | 789 (58) | 34.36 | 97.89 | 797 | 28,085 | Lynch et al., 2025 |
| *C. sativa* BCMb (including Y) | 0.77 | 76.86 | 54.20 | 669 (53) | 34.20 | 94.97 | 468 | 24,422 | Lynch et al., 2025 |
| *C. sativa* GRMa (including Y) | 0.82 | 77.20 | 53.30 | 1,011 (100) | 34.75 | 95.06 | 1,235 | 29,938 | Lynch et al., 2025 |
| *C. sativa* GRMb (including X) | 0.75 | 76.05 | 54.50 | 474 (35) | 34.23 | 97.64 | 546 | 25,659 | Lynch et al., 2025 |
| *C. sativa* KOMPa (including X) | 0.76 | 74.08 | 54.20 | 689 (42) | 34.43 | 97.55 | 905 | 27,126 | Lynch et al., 2025 |
| *C. sativa* KOMPb (including Y) | 0.78 | 76.50 | 55.12 | 651 (62) | 34.28 | 94.88 | 516 | 23,860 | Lynch et al., 2025 |
| *H. lupulus* haplotype *a* (including X) | 2.46 | 253.06 | 187.64 | 6 (0) | 38.97 | 99.60 | 0 | 28,827 | this study |
| *H. lupulus* haplotype *b* (including Y) | 2.37 | 243.02 | 182.16 | 11 (2) | 39.06 | 96.90 | 0 | 26,697 | this study |
| *H. lupulus* 10-12 (including X and Y)<sup>1</sup> | 2.67 | 250.77 | 184.55 | 2 (X=2, Y=0) | 39.13 | 98.02 | 27 | 26,490 | Akagi et al., 2025 |

<sup>1</sup>In the *H. lupulus* 10-12 assembly, only the sex chromosomes were phased, whereas the autosomes remained unphased.

The *C. sativa* and *H. lupulus* X chromosomes are gap-free, while their Ys have one and two gaps, respectively. Homologous chromosomes can be recognized between the dioecious species, with large syntenic regions, and showing that most of the sex chromosome is homologous with *T. cannabina* chromosome 8 (Fig. 1c).

### Genome annotation

The nuclear genomes of all three species are highly repetitive (Table S4), and the larger *H. lupulus* genome size reflects its higher repetitive sequence content (the total length contributed by such sequences is 3,501 vs. 1,211 Mb in hemp, and only 481 Mb in *T. cannabina*; Table S4). As in many other plants, LTRs were the most abundant repeat type (56.68% and 64.59% and 30.81% of the repetitive sequences in hemp, hops, and *T. cannabina*, respectively).

The *C. sativa a* and *b* haplotypes included 23,966 and 22,827 annotated protein-coding genes, respectively; the counts for in *T. cannabina* are similar, and somewhat higher for *H. lupulus* (Table S3, S5). Similarly high percentages of complete conserved BUSCO genes in the embryophyta_odb10 database were found in all three species (Table S3), suggesting high completeness of our genome assemblies and annotation.

### The sex-linked regions of *C. sativa* and *H. lupulus*

We performed short-read re-sequencing on 30 individuals from both *C. sativa* and *H. lupulus* (15 of each sex in each species; Fig. S1). After quality control, we obtained 4,664 and 11,030 million clean reads, with mean depths 23.10 and 18.46, respectively, and high mapping ratios to both haplotypes (Tables S6-S9).

We integrated the results of Y-specific k-mers (Y-mer), F_ST_, CQ, and collinearity to detect SLRs. First, Y-mer density confirms that chromosome 10 carries male-specific regions in both species, identifying the Y haplotypes (Fig. 2a and b; Fig. S2). Differentiation between the sexes, measured as F_ST_, can also detect SLRs, as the values largely reflect different frequencies of SNP variants present in both the X and Y haplotypes. In hemp, low F_ST_ values support the left-hand undifferentiated PAR (0-28.17 Mb) indicated by the Y-mers, and the SLR and PAR can be accurately distinguished on the X and Y chromosomes (Fig. 2a and g, Fig. S3, S4). F_ST_ values rarely reach the maximum value of 1/3 expected under long-term complete sex-linkage (this probably reflects high repetitive sequence contents of both the Y- and X-linked regions). The CQ values of hemp exhibited low sensitivity (Fig. S5). However, in the hop samples, the F_ST_ values do not decline strongly at the left, and are also high for the autosomes (Fig. S6, S7), suggesting that the males and females derive from different strains (Fig. S1), and hops are indeed subdivided into named strains^23^. For our hop sample, this population structure compromises such analyses and obscures any lower values in the PAR. Although the PAR is still detected by our changepoint analysis, it is not clear enough for accurate determination of the PAR boundary relative to the SLR (Fig. 2b, 2h). As F_ST_ measures differentiation, not divergence, it can be large even when divergence is small. Therefore, although the population structure in our hop sample compromises F_ST_ analyses, we can use CQ values on Y chromosome divergence to detect the PAR-SLR boundaries in hop. In hop, the observed CQ profile aligns reasonably well with theoretical expectations, indicating that Y-linked reads map primarily to their respective haplotypes (Fig. 2b, Fig. S8). We identified the hop X-SLR based on its homology to the Y-SLR (Fig. 2f, 2h).

**Figure 2:**
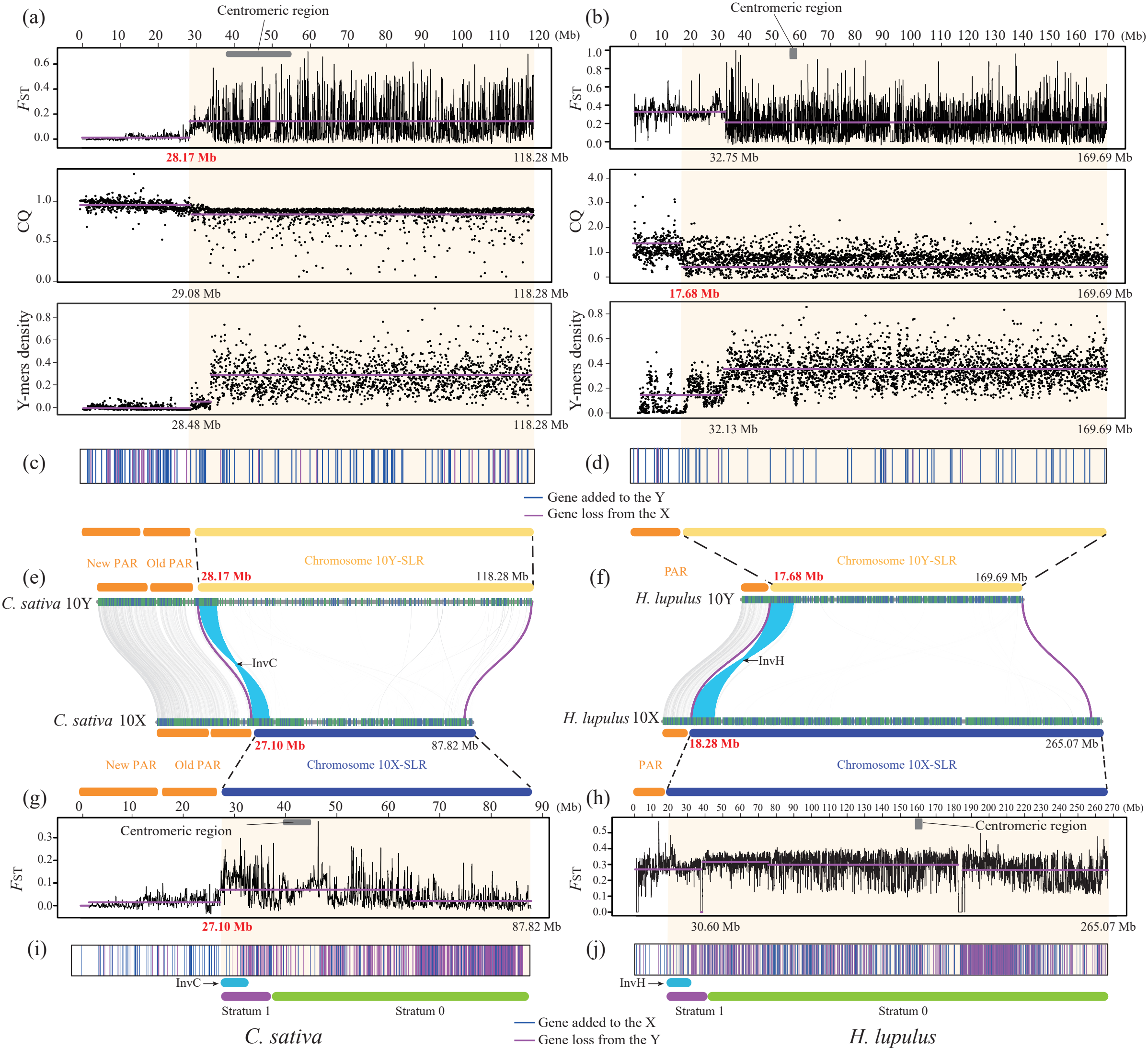
Sex chromosome features and sex-linked regions (SLRs) in *C. sativa* (on the left) and *H. lupulus* (on the right). (a-b) The top sets of graphs show the results of three analyses supporting the identification of the Y-SLRs, CQ values and Y-mer density (both in 50-kb non-overlapping windows), and F_ST_ values between male and female individuals, in 100-kb overlapping 10-kb windows, analysed based Weir & Cockerham’s estimator^120^ (F_ST_ values between the sexes, using the X assembly positions are shown in parts g and h). Magenta horizontal lines in the plots indicate the different values in the regions identified by changepoint analyses. The SLRs are coloured cream, with the inversions shown in cyan blue in parts e, f, i and j. The inversions were tested at the pangenome level in Figure 3. (c-d) Potentially Y-specific genes, based on the haplotypes assembled from the three species in Figure 1. Magenta vertical lines in (c) and (d) indicate gene losses from the X, and blue vertical lines represent genes added to the Y haplotypes. (e-f) Synteny analysis comparing gene orders in the X and Y assemblies of *C. sativa* and *H. lupulus*. The magenta lines indicate the two ends of the SLRs inferred in parts (a-b) and (g-h). (i-j) X-specific genes inferred similarly to the Y ones in a-d, using the indicated line colours.

The hop X assembly is about three times larger than the hemp X, whereas the hop Y assemblies are only about 40% larger than the hemp Y (Fig. 3, Table S5). In addition, we confirms a fusion of the hemp chromosome 10 PAR with an autosomal region, which is also present in assemblies of two other cultivars (Carmagnola and Otto II)^22^. In our sequenced strain, this fusion region includes 1,116 protein-coding genes (Table 1). Our *T. cannabina* assembly shows that this added region corresponds to one arm of its chromosome 1 and 10, likely represent a terminal fusion or a reciprocal translocation involving a small part of an ancestral hemp PAR, with the fusion breakpoint near putative pericentromeric regions (Fig. S9, S10). As this newly added region is undifferentiated between the hemp X and Y haplotypes (Fig. 2a, e and g), it must have formed a new PAR, and Fig. 2e distinguish this from the “Old PAR”, which is ancestral and shared with hops.

**Figure 3:**
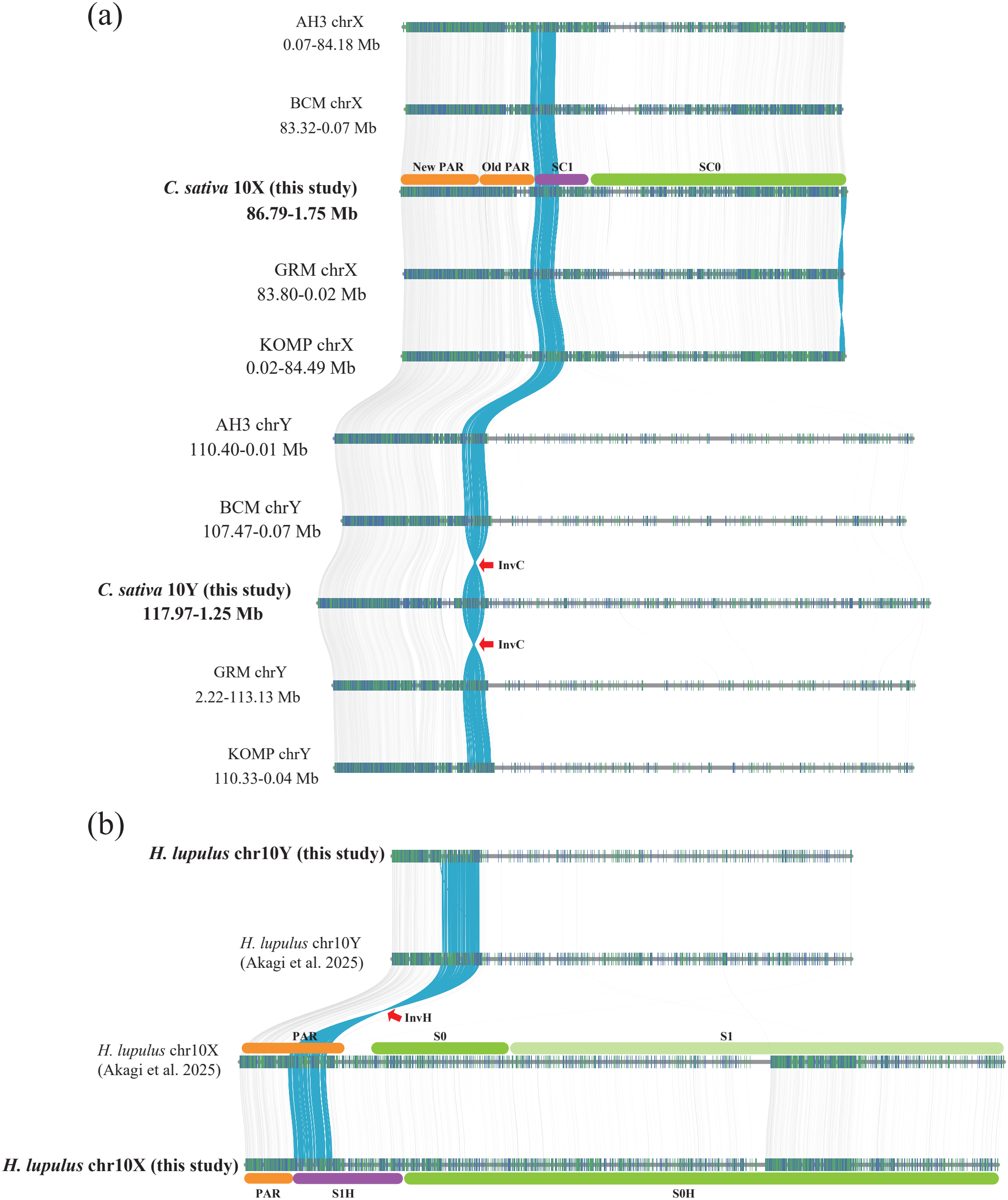
Collinearity analysis among the sex chromosomes of hemp and hop. (a) Five *C. sativa* genome assemblies, and (b) two from *H. lupulus*. Blue lines denote the inverted, but otherwise syntenic, blocks mentioned in the text.

Synteny analysis revealed inversions between the X and Y assemblies near the PAR boundaries, termed InvC in hemp and InvH in hops (Figs. 2e and f, Table 2). We infer that both InvC and InvH occurred on the Ys, as genes in both species’ X assemblies are syntenic across the region (Fig. S11). These Y inversions are independent, as their sizes differ and they include very different numbers of protein-coding genes (132 in InvC and 318 in InvH, with only eight genes having homologs in both species). In hemp, inversions are polymorphic, with InvC specific to our sequenced hemp strain and the hemp GRM strain having an X-linked inversion absent in other X assemblies (Fig. 3a). InvH is shared among the two available hop lineages (Fig. 3b), and could have been involved in suppressing Y-X recombination.

**Table 2:** The sex chromosomes in *C. sativa* and *H. lupulus*.

|  | *C. sativa* |  |  |  | *H. lupulus* |  |  |
|  | Fully sex-linked |  | PAR<sup>2</sup> |  | Fully sex-linked |  | PAR |
|  | X | Y | Old PAR | New PAR | X | Y |  |
|---|---|---|---|---|---|---|---|
| Regions with CQ values suggesting sex-linkage (Mb) | 32.73- 87.82 | 29.08-118.28 | N/A | N/A | 22.98-265.07 | **17.68-169.69** | N/A |
| Inverted regions (InvC or InvH) | 27.80-31.81 | 28.88-33.04 | N/A | N/A | **18.28**-31.70 | **17.68**-31.57 | N/A |
| Regions with high F<sub>ST</sub> values detected by change-point analysis | **27.10-87.82** | **28.17-118.28** | N/A | N/A | 30.60- 265.07 | 32.75-169.69 | N/A |
| Regions with high Y-mer density | N/A | 28.48-118.28 | N/A | N/A | N/A | 32.13-169.69 | N/A |
| Inferred sex-linked regions (including S0 and S1) and PARs (total sizes in Mb) | **27.10-87.82** (60.72) | **28.17-118.28** (90.11) | 16.59-27.10 (10.51) | 0-16.59 (16.59) | **18.28-265.07** (246.79) | **17.68-169.69** (152.11) | 0-18.28 (18.28) |
| Total length occupied by repeats (percentage of the length occupied by repeats) | 47.74 (78.62) | 87.36 (96.65) | 7.75 (73.74) | 9.98 (60.16) | 182.32 (73.88) | 123.41 (81.12) | 11.53 (63.07) |
| Total length occupied by TEs (percentage of the length occupied by TEs, termed “TE densities”) | 46.96 (77.34) | 86.95 (96.49) | 7.71 (73.37) | 9.63 (58.05) | 180.13 (72.99) | 123.39 (80.59) | 11.20 (61.27) |
| Number of protein-coding genes (density, defined as genes per Mb) | 1,521 (25) | 618 (7) | 390 (38) | 1,116 (75) | 2,064 (8.4) | 624 (4.1) | 488 (26.7) |
| Number of inserted genes<sup>1</sup> | 125 | 95 | 24 | 32 | 374 | 65 | 6 |
| Number of genes lost<sup>1</sup> | 13 | 765 | 6 | 13 | 4 | 733 | 3 |
| Percentage of ancestral genes lost (%)<sup>1</sup> | 0.92 | 54.33 | 1.69 | 1.18 | 0.22 | 40.56 | 0.80 |
| Number of gene duplications (with percentages in parentheses) | 831 (54.64) | 357 (57.77) | 126 (32.31) | 317 (28.41) | 1,282 (62.11) | 372 (59.62) | 173 (35.45) |

<sup>1</sup> Estimated using the homologous region (with 2,344 protein-coding genes) of the *T. cannabina* chromosome 8.
<sup>2</sup> The PARs on the X and Y chromosomes of both species are highly similar, and values shown are those for the X haplotype.
Note: Bold font indicates the left-hand boundaries of the regions indicated, in megabases (Mb) in our assemblies.

### Evolution of X- and Y-linkage in *C. sativa* and *H. lupulus*

We used synonymous site divergence between X- and Y-linked pairs of alleles (*K*_S_ estimates for gametolog pairs) and gene tree topologies from our phased reference haplotype assemblies (Table 1) to test whether different fully sex-linked regions evolved at different times and formed evolutionary strata. Values of *K*_S_ for X-Y gametolog pairs of allelic sequences support previous conclusions^18,22^ that genes across most of the X assemblies often have values exceeding those between *Cannabis* and *Humulus* homologs (*K*_S_ C-H), indicating that complete sex-linkage evolved before hemp and hop diverged, in an ancient stratum termed S0 (hemp mean *K*_S_ X-Y 0.38, mean *K*_S_ C-H 0.24; hop mean *K*_S_ X-Y 0.27, mean *K*_S_ C-H 0.24; Fig. 4a, b, and g; Fig. S12). We found no evidence that this shared S0 is divided into the previously proposed distinct strata, the S0 and S1 of Akagi et al^18^; indeed, the divergence is too high (S0 mean *K*_S_ X-Y 0.27) to be used to infer different strata within S0 (the slightly lower *K*_S_ in genes at the right-hand end of the hop X chromosome may reflect repeat content and base composition differences in this region, but the absolute values are still very high in this region, and remain similar to the C-H estimates). In both species, however, genes at the left end of the species’ SLRs (27.10-37.82 Mb in hemp and 18.28-41.10 Mb in hop) have values much lower than the C-H ones, confirming earlier conclusions^22^ that recombination stopped in these regions after the species split, independently creating younger S1 strata. We designate these as S1C and S1H, in hemp and hop, respectively (Fig. 4a, b, and g; Fig. S12).

**Figure 4:**
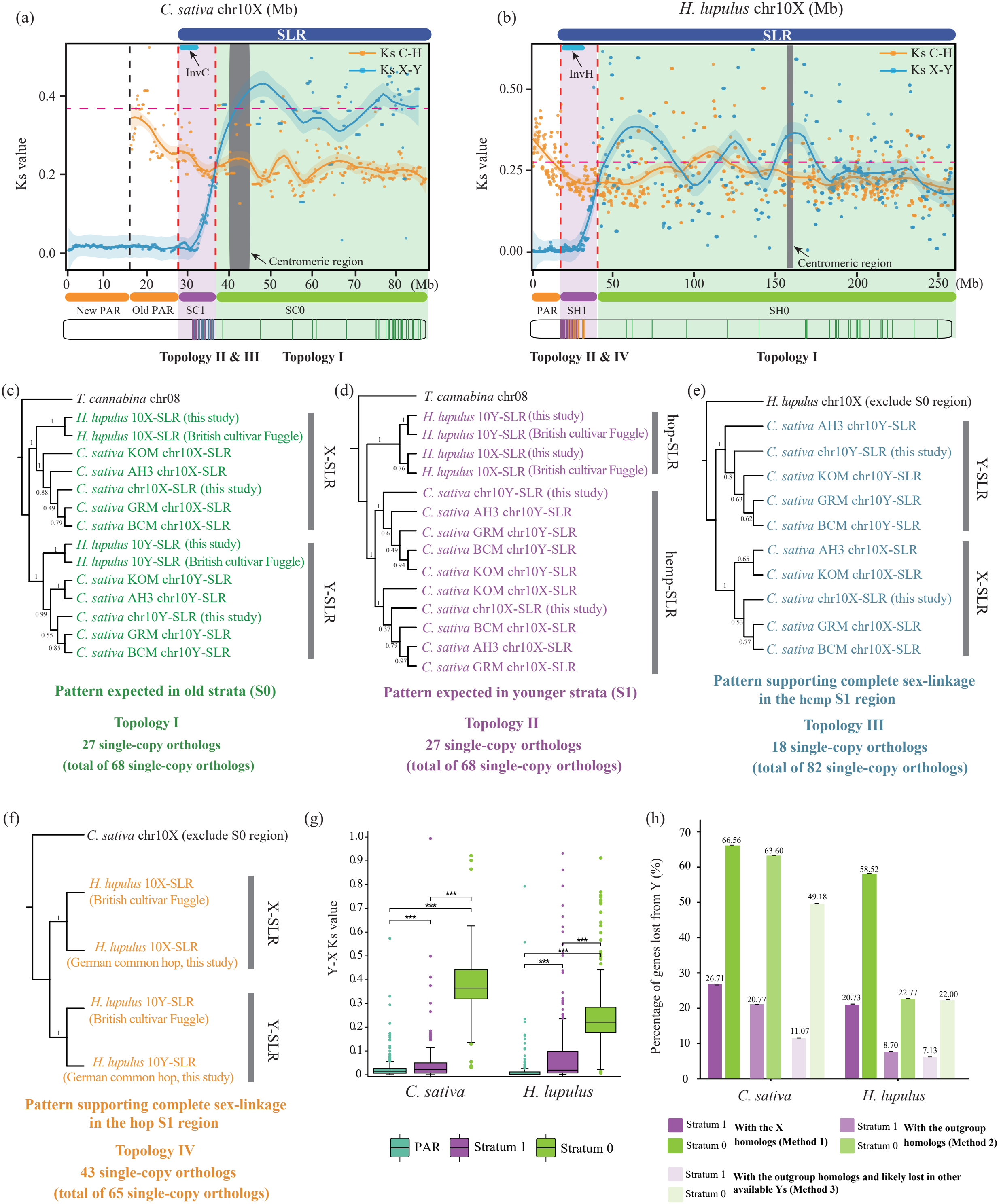
Evolutionary strata in *C. sativa* and *H. lupulus*. (a-b) Estimated *K*_S_ values between X and Y gametologs in 100-kb sliding windows with a 10–kb step size (the blue lines and narrow ribbons show medians with 95% confidence intervals), and between single-copy orthologues (SCOs) in the *Cannabis* and *Humulus* 10X assemblies (yellow lines and ribbons). (c-f) Gene tree topologies for the X and Y SCOs, including comparisons among different hemp lineages, different hop lineages; the numbers of SCOs supporting each topology are shown. Genes with different topologies are also indicated below each *K*_S_ value plot, with colours matching parts c-f. Red horizontal dashed lines in the *K*_S_ value plots show the mean Y-X values for the two dioecious species’ older stratum (S0) genes, and cyan-blue bars within these species S1 strata indicate the positions of the inversions also shown in parts e and f of Figure 2. Topologies I suggest that recombination between the evolving X and Y stopped before the split of the two species, defining stratum S0 genes. Topology II SCOs are ones whose gene trees suggest that X-Y recombination stopped after *C. sativa* and *H. lupulus* split. Using the reciprocal species’ chr10X (excluding S0) as an outgroup, analysis of S1 regions in hemp (Topology III) and hop (Topology IV) consistently supports complete sex-linkage. (g) Median *K*_S_ estimates for the X-Y gametologs in each inferred stratum of the two dioecious species (the central line within each box). Asterisks above the horizontal lines between each pair of boxes indicate the *p*-values in two-sided Wilcoxon signed rank tests (*** indicates *p* ≤ 0.001). The upper and lower box boundaries correspond to upper and lower quartiles, respectively. The whiskers represent the maxima and minima within 1.5× interquartile range. (h) Percentages of Y-linked gene losses estimated for each stratum in both species. The diagram shows that similar results are obtained using the X chromosome of the same species (Method 1), or by comparing with the genes present on the homologous chromosomes of either the outgroup Cannabaceae species (Method 2), or comparisons across all available genome assemblies, including four hemp lines (AH3M, KOMP, GRM, and BCM) and the hop cultivar British Fuggle (Method 3).

To validate the old S0 stratum, and the younger ones, SC1 and SH1, we also analysed gene tree topologies from five hemp and two hop strains. Gene trees can use data from many more sites than divergence estimates using synonymous sites. To root the trees, we used gametolog pairs that also had single-copy orthologs (SCOs) in *T. cannabina* chr08a; note that, although S0 is physically much larger than the regions with lower, but still substantial, Y-X divergence, its gene density is much lower. Among these, 27 SCO topologies indicate complete sex-linkage before the hemp-hop split (topology I in Fig. 4c), and these are all in the S0 region; 27 genes suggest recombination suppression after the split (topology II in Fig. 4d), identifying the possible S0 and S1 strata, respectively (Fig. 4a-d, Table S10, S11).

We also tested for recombination suppression within S1 across multiple lineages within each dioecious species, using the other as an outgroup (Table S10). In hemp (with hop sequences as outgroups), 22% of S1C SCOs cluster by gametologs (Fig. 4e), of which only one was within InvC, indicating that this inversion did not cause their complete sex-linkage. Reciprocally, using hemp sequences as outgroups, 66% of S1H SCOs clustered by gametologs; 38 of these 65 SCOs are located within InvH (Fig. 4f), which may thus have been involved in the formation of S1H.

Starting immediately to the right of each inverted region, the *K*_S_ values for genes increase with proximity to the S0 stratum (Fig. 4a, b). A potential alternative to evolution of young strata is therefore that this pattern of steadily changing *K*_S_ values might reflect linkage disequilibrium (LD) in rarely recombining pericentromeric regions physically close to centromeres, as recombination rates typically increase with distances from centromeres^24,25^. To evaluate the possibility of such a “centromere effect”, we determined the centromere locations (see Methods), which confirmed the previous conclusion^18,22^ that much of the old stratum of complete sex linkage of both species’ metacentric sex chromosomes overlaps with pericentromeric heterochromatic regions. The centromeric regions of hemp were assigned to ∼40-45 Mb on the X and ∼38-55 Mb on the Y chromosome (Fig. S13). Both centromeric regions lie near the left-hand end of the old stratum (Fig. 2a, g; Fig. 4a, b). Overall, it is thus likely that the hemp pericentromeric regions extend beyond S0. We detected known hop centromeric repeat sequences near 160.25 Mb in our X assembly, and 56.75 Mb in the Y assembly (Fig. S14), consistent with previous analyses^18,22^. Both members of this species’ chromosome pair are much larger than in hemp, partly because the pericentromeric heterochromatic regions are greatly expanded. Importantly, however, many genes within SC1 and SH1, support completely suppressed Y-X recombination, and thus the evolution of young strata, apparently excluding this alternative.

### Gene gains and losses, genetic degeneration

To further test the apparently young fully sex-linked strata in the hemp and hop sex chromosomes, we quantified degeneration, because this requires complete sex-linkage. We first identified homologs of X or Y-linked genes in each dioecious species and the outgroup, to determine the numbers of ancestral genes in the sex-linked regions. As a gene found only in an X- or Y-linked region may not be consistently X- or Y-specific, we again used other published assemblies of each species for our inferences (Table S12). Consistent with having been Y-linked for a long time, the S0 regions have lost high proportions of genes from the Y, in both species, using three different estimates (Table 2, Fig. 4h; Tables S12), as previously concluded^18,22^. Losses from the possible S1 strata are lower, in both species, but at least 11 and 7% of genes have been lost from the hemp and hop Y-linked regions, respectively (Table 3). This is high enough to definitively support the conclusion that recombination has completely ceased in at least portions of these regions in males.

**Table 3:** Repetitive sequence statistics and estimated numbers of genes, with two estimates of numbers of genes lost, for the older and possible younger evolutionary strata in *C. sativa* and *H. lupulus*.

|  | *C. sativa* |  | *H. lupulus* |  |
|  | Young stratum<br>(S1C) | Old stratum<br>(S0) | Young stratum<br>(S1H) | Old stratum<br>(S0) |
|---|---|---|---|---|
| Positions in the X assembly (size of the region in Mb) | 27.10-37.82<br>(10.72) | 37.82-87.82<br>(50.00) | 18.28-41.10<br>(22.82) | 41.10-265.07<br>(223.97) |
| Estimated total number of TEs (percentage of the length) | 12,961<br>(73.88%) | 61,429<br>(78.08%) | 18,158<br>(71.25%) | 150,826<br>(73.17%) |
| Estimated number of LTR-Gypsy elements (percentage of the length) | 2,225<br>(21.92%) | 11,137<br>(23.72%) | 7,955<br>(46.71%) | 88,042<br>(51.12%) |
| Estimated total number of protein-coding genes (genes per Mb) | 307 (28.63) | 1,214 (24.28) | 275 (13.51) | 1,789 (7.98) |
| **Estimates of gene losses from the Y**<br>**Method 1: Based on counts of genes in the X and Y assemblies of each dioecious species** |  |  |  |  |
| Estimated total numbers of genes lost from Y | 82 | 808 | 57 | 1,047 |
| Percentage of genes lost | 26.71 | 66.56 | 20.73 | 58.52 |
| **Method 2: Based on the homologous chromosome of outgroup species** |  |  |  |  |
| Estimated total numbers of genes lost from Y | 59 | 706 | 36 | 697 |
| Percentage of genes lost | 20.77 | 63.60 | 8.70 | 22.77 |
| **Method 3: Based on the homologous chromosome of outgroup species and likely loss from other available Ys of the two dioecious species** |  |  |  |  |
| Estimated total numbers of genes lost from Y | 28 | 391 | 29 | 666 |
| Percentage of genes lost | 11.07 | 49.18 | 7.13 | 22.00 |

Using the outgroup, we also detect a higher total number of insertions into the hop X-SLR (Table 2; Fig. 2c and i versus 2d and j), and more duplicated genes in terms of both number and proportion in the hop X- and Y-SLRs than in hemp (Table 2, Tables S12, S13). This can partly explain the apparently lower proportion of gene losses from the hop than the hemp Y-SLR, despite both species having similar absolute differences between the estimated numbers of X- and Y-linked genes.

### Repetitive sequence accumulation

Another evidence of a lack of recombination is high repetitive sequence density. The Y-linked regions of both hemp and hop indeed have the expected high densities compared with their PARs (Table 2).

Despite their shared ancestral SLR, the hemp and hop SLR sizes differ greatly. The hemp Y-SLR is larger than its X counterpart (90.1 vs. 60.7 Mb), but the hop X-SLR is substantially larger than the Y (246.8 vs. 152.1 Mb; Table 2). While our analysis confirms substantial gene losses from both species’ Y chromosomes, these cannot account for these X-Y size differences (Fig. 4h, Fig. 5a). As the hemp Y-SLR contains 96.65% repetitive sequences, the hop one (only 81.12% repetitive) may have undergone deletions (Table 2). Expansion of the pericentromeric regions might also have allowed enlargement of the hop X chromosome, as documented in willow species^26,27^.

**Figure 5:**
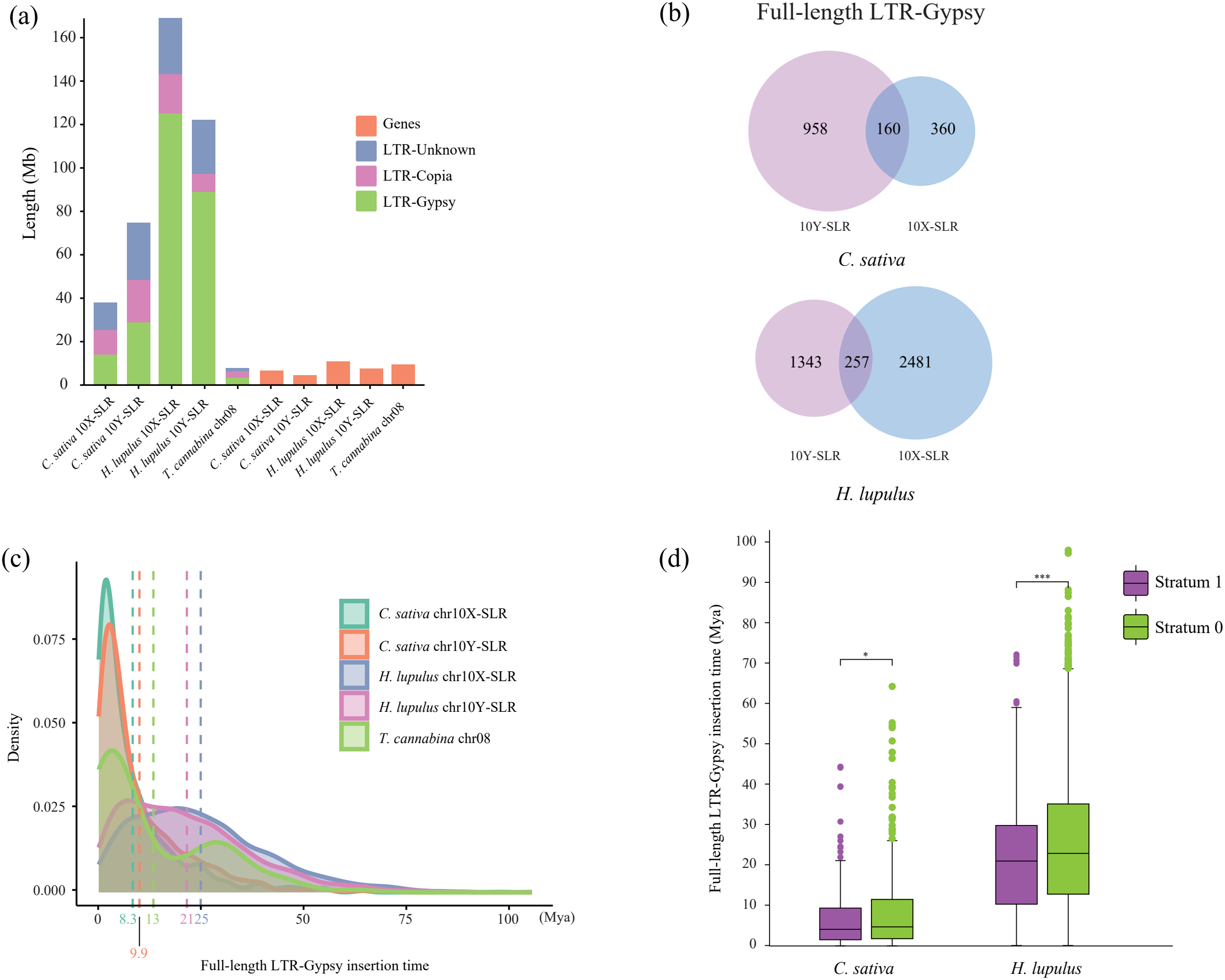
Analysis of sex chromosome heteromorphism in *C. sativa* and *H. lupulus* (a) Lengths of sequences mapping to genes, and to the three most prevalent types of LTR transposable elements present (gene and LTR element densities) in the X and Y SLRs, and the same measures for the homologous *T. cannabina* chr08. (b) Venn diagram showing numbers of full-length LTR-Gypsy elements (defined as >90% homology) in the dioecious species’ SLRs, illustrating the larger number of insertions in the *C. sativa* 10Y- than X-linked region, and the opposite difference in *H. lupulus*. (c) Proportions of full-length LTR-Gypsy elements with different insertion time estimates in Mya (x axis) in the *C. sativa* and *H. lupulus* sex-linked regions (SLRs) and the entire *T. cannabina* chr08. Dashed vertical lines of different colours indicate mean insertion times in the different species. (d) Estimated insertion times of full-length LTR-Gypsy in the two *C. sativa* and *H. lupulus* strata, showing the older time estimates in both *H. lupulus* strata (two-sided Wilcoxon signed rank test; *: *p* ≤ 0.05, ***: *p* ≤ 0.001). The boxplot elements are described in the Figure 3 legend.

LTR-Gypsy elements abundant in the SLRs (Table 2, Fig. S15). Full-length LTR-Gypsy insertions are more numerous in the Y- than the X-SLR of *C. sativa*, while the opposite is observed in *H. lupulus*, with only a small fraction shared between the sex chromosomes in each species (Fig. 5a, b). The tendency of both species’ Ys to accumulate LTR-Gypsy elements may simply reflect “sampling” by the SLRs of the genome-wide TE repertoire, as in many other plant genomes^28–30^, rather than selective amplification of specific TE types.

Estimates of insertion times based on LTR sequence divergence confirm that most full-length LTR-Gypsy sequences represent recent insertions (Fig. 5c), and considerably post-date the origin of the old sex chromosome strata. In each species, most full-length LTR-Gypsy insertions in the S0 stratum are estimated to be older than the age of its S1 stratum (Fig. 5c, d); they were therefore probably fixed in the older X-linked region before the younger strata evolved. The hop results are puzzling, as its insertions appear to be old in both strata (averaging around 21 Mya for S1, versus about 23 Mya for S0, Fig. 5d). Although it is possible that S1H evolved long before the *C. sativa* S1C, explaining the difference for S1 insertions, their S0 is a shared ancestral stratum, and insertions fixed in the ancestral stratum should not be much older in one species than the other. Probably, therefore, many changes in the long time since the two lineages separated have obscured the insertions’ history, including losses of old insertions from Y-SLRs, consistent with the size differences just discussed.

### Candidate sex determining genes in the old strata of the *C. sativa* and *H. lupulus* X

As *C. sativa* and *H. lupulus* share an X/A balance sex-determining system, their primary sex-determining factor should be in the shared S0 region of the X (see the Introduction). To identify candidates, we therefore followed previous studies^18,22^, and searched for such genes that also have higher expression in females than males during the developmental stage relevant for sex determination. We also used transcriptome data from the early L2 vegetative (pre-flowering) stages, as sex differences in development probably start at or before the onset of flower development (Table S14)^31^. This yielded only a single S0 region protein-coding gene (Fig. 6a), the *TM8* homolog already proposed as a sex-determining gene for this species^31^. *TM8* appears to be X-specific in all available hemp and hop genome assemblies (Table S15)^18,20^, but its female-to-male (F/M) expression ratio significantly exceeds the 2:1 ratio expected from gene dosage alone, and expression is negligible in hemp males (Fig. 6d, Table S14). We also evaluated four other previously proposed sex determination candidates, *EXER*, *ACS*, *REM16* and *KAN4*, all of which are X specific genes^18,21,22^. In hemp, all five of these candidates, including *TM8*, cluster near the end of the right-hand arm of the X assembly, within the S0 region (in the hop X assemblies, the *EXER* gene is distant from the other four; Fig. 6c). *ACS* is involved in ethylene biosynthesis^22^, while *EXER* is an ethylene receptor involved in ethylene signalling^18^. The *REM16* expression patterns in the first three stages of hemp sampled were similar to those for *TM8*. The *ACS* gene also shows female-biased expression in both hemp and hop, but in this case across all stages except for L2 (Fig. 6a, d). Surprisingly, given the dosage difference in X-linked copy numbers, *KAN4* showed no significant differential expression between male and female individuals in any of the first three stages analysed, and *EXER* was similar (Fig. 6d). These two genes might be expressed in specific developmental stages that have not yet been examined, or they could be dosage compensated in the stages studied. In the hemp GRM assembly^20^, *EXER* has a highly diverged Y-homolog (amino acid identity is only 28.6%), which may be a degenerated allele that has not been deleted in this strain (Table S15).

**Figure 6:**
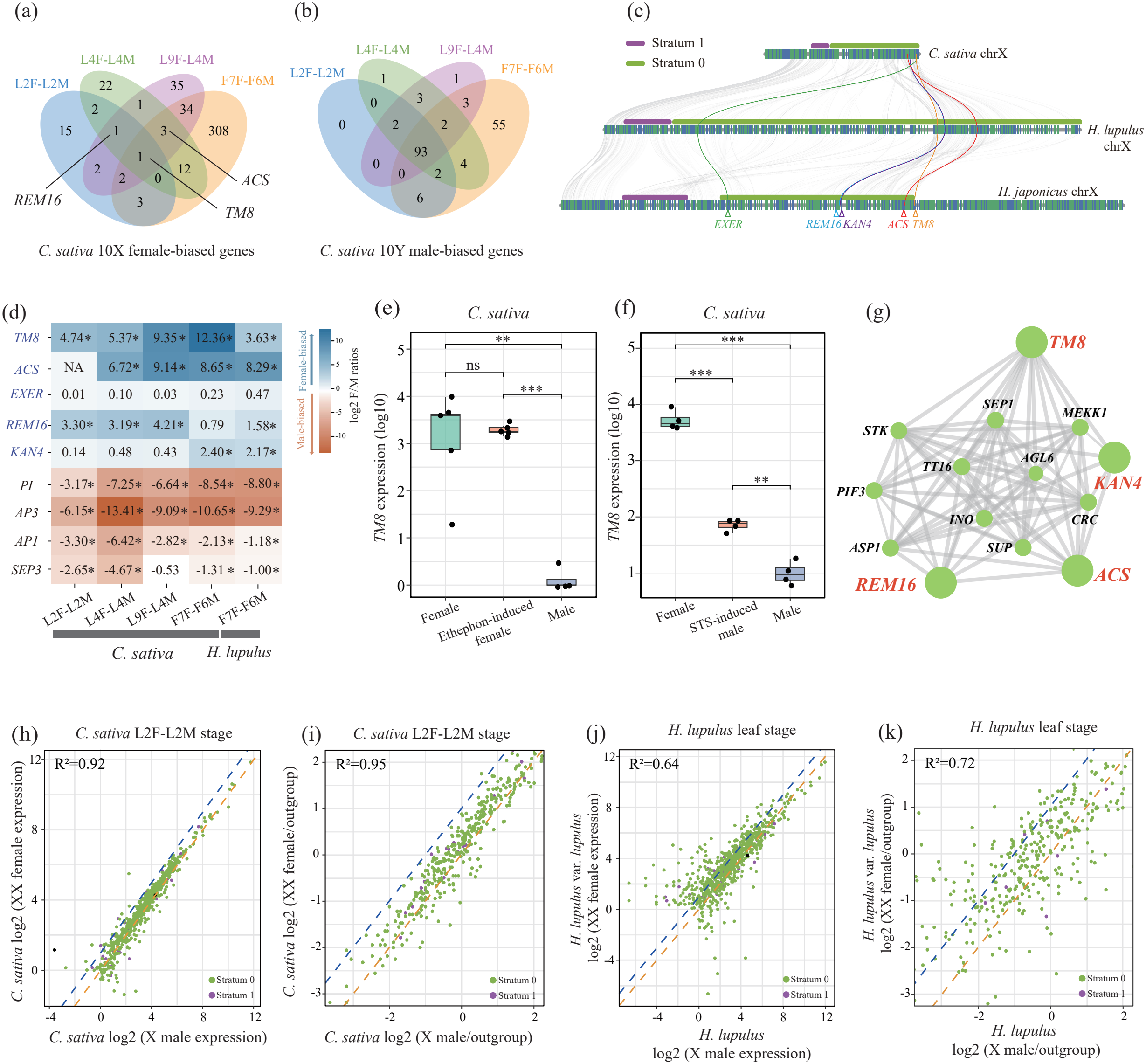
Candidate sex-determining genes in the *C. sativa* and *H. lupulus* X chromosome assemblies. Venn diagrams showing that (a) in transcriptome datasets from *C. sativa*, only one X-SLR gene, *TM8*, has female-biased expression in all four development stages studied, whereas (b) 93 Y-SLR genes show male-biased expression in all four stages. (c) Comparison of gene orders between the homologous regions of the X haplotypes of *C. sativa*, *H. lupulus*, and *H. japonicus*. The green segments in the middle of the bars above each panel indicate the inferred Stratum 0, and the purple segments indicate Stratum 1. Strata 0 and 1 locations in the *H. japonicus* X followed those reported by Akagi et al.^18^. The five sex-determining candidates, *TM8*, *EXER*, *ACS*, *REM16* and *KAN4*, are labelled and indicated by coloured lines. (d) Gene expression ratios estimated in different stages in *C. sativa* and *H. lupulus*. The cell colours and the numerical values indicate log2FoldChanges (Female/Male), with ratios ≥ 1 classified as female-biased expression (shown in dark blue), and ≤ −1 male-biased expression (orange). Asterisks indicate genes with significantly female-biased or male-biased expression by Wald test. (e-f) Expression levels (log_10_-transformed counts) of the *TM8* gene in ethephon-induced female flowers in genetically male plants, male flowers induced by silver thiosuphate (STS) in genetically female plants, and their respective controls (flowers corresponding to the plants’ genetic sex); the significance of expression differences was tested with two-sided Wilcoxon signed rank tests (**: *p* ≤ 0.01, ***: *p* ≤ 0.001, ns: not significant). (g) Co-expression of the significantly female-associated module network. Nodes indicate genes, with the sex-determining candidates labelled in red. (h-k) Analysis of dosage compensation in *C. sativa* and *H. lupulus*. (h, j) Genes lacking Y gametologs in our assemblies (Method 1 in the text and Table 2). (i, k) Genes also lacking Y gametologs and identified as single-copy orthologs between hop/hemp X-SLR-specific genes and *T. cannabina* chr08a. The blue dashed line indicates the expectation for genes present only on the X-SLR without dosage compensation, and the orange one indicates complete dosage compensation. The r^2^ values shown are for linear regressions. Table S13 defines the criteria for the existence of dosage compensation.

Both male and female hemp plants can undergo floral sex reversal under ethylene treatment^32,33^, and therefore several of the genes mentioned above that respond to ethylene are plausible sex-determination candidates. Moreover, a *TM8*-like gene, *ERAF17*, is associated with female flower development in the monoecious cucumber (*Cucumis sativus*) and its expression responds to ethylene^34^. Expression profiling indicates that *TM8* is ethylene-responsive: in ethylene-induced sex reversed hemp strains^32,33^, *TM8* expression was higher, compared with controls, in genetically male plants in which female flower development was induced by ethephon, and it is markedly lower when male flower development was induced in genetic females by silver thiosulfate (Fig. 6e, f). To further investigate potential roles of candidate genes in floral development, we performed co-expression analysis (WGCNA). Transcripts from *TM8* were co-enriched with *ACS*, *REM16*, and *KAN4*, but not with *EXER* (Fig. 6g).

In the hermaphroditic plant *S. lycopersicon* (tomato), over-expression of *TM8* leads to suppressed expression of the *PI* and *AP3* stamen development genes, leading to abnormal stamens and reduced pollen viability^35^. As these genes act downstream in the flower development process, the hemp and hop X-linked *TM8* orthologs might act downstream of the (unknown) sex-determining trigger, with high *TM8* expression promoting female development and suppressing male flower structures, while low expression allows male development. We tested whether the hemp *TM8* has maintained the same function over the long divergence times between different plant species. Experimental over-expression of hemp *TM8* in *Arabidopsis thaliana* transgenic lines indeed suppressed stamen development, similarly to the effect in *S. lycopersicon*; as it also suppressed sepal and petal development, it may also promote female secondary sexual characters in hemp (Fig. 7s-v). We did not test the hop *TM8*, whose amino acid sequence differs from that of its hemp homolog (the *Ka* value is 0.46, see Fig. S16), and the function of *TM8* in hop remains to be further studied. However, the the *TM8* genes of hemp and hop retain conserved protein domains, suggesting that they encode a functionally similar protein in both species (Fig. S17), and *Ka*/*Ks* value between their sequences is only 0.13. Fig. S16 shows similarly low *Ka*/*Ks* values for three other candidates (the exception is *REM16*).

**Figure 7:**
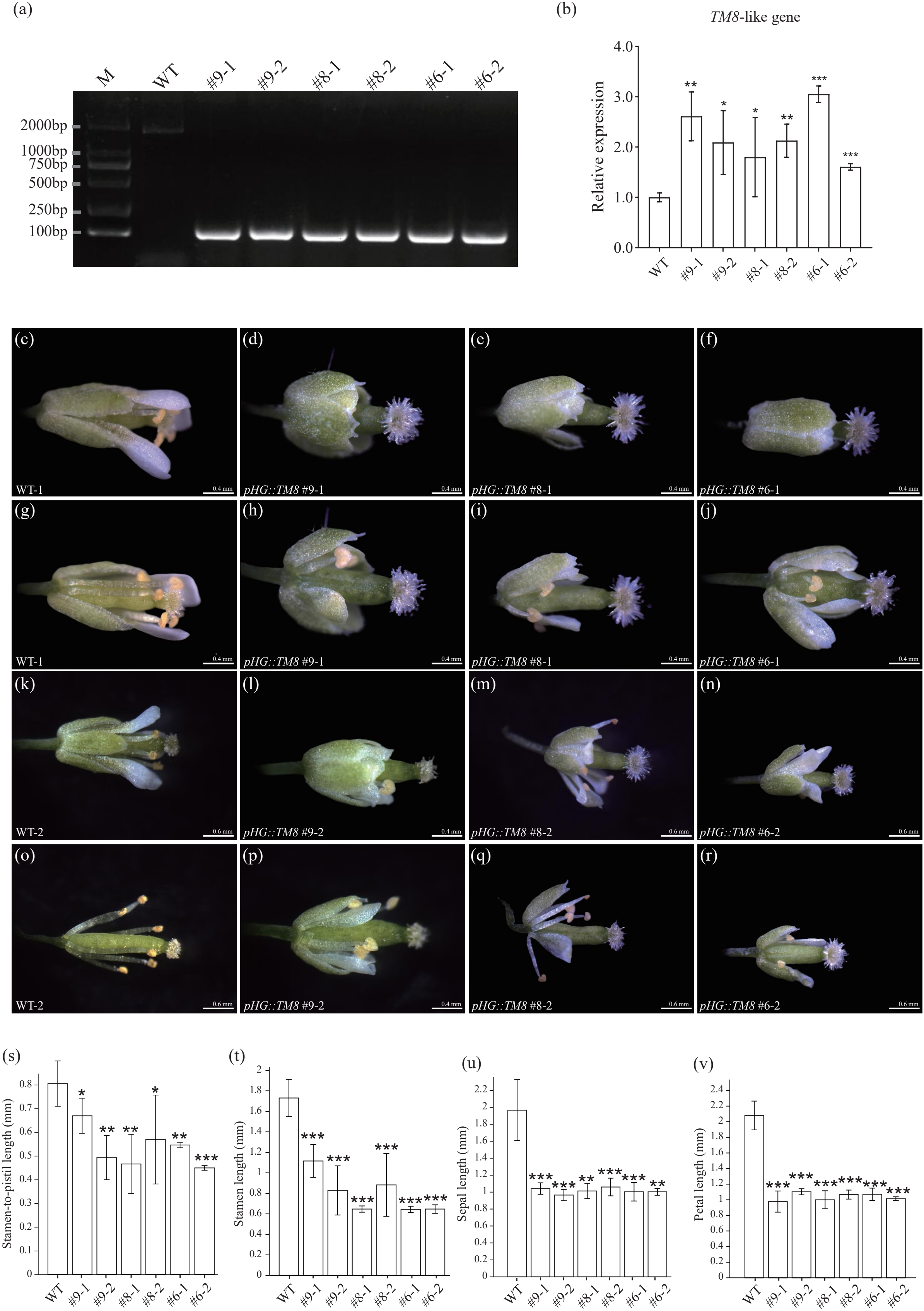
Tests of the *TM8*-like gene effects on flower phenotypes in transgenic *A. thaliana*. (a) PCR genotyping by 2% agarose gel electrophoresis of wild-type (lane 2, labelled WT, with no detectable amplification) and T2 transformants using *TM8*-specific primers (based on the Casat10Xg0323800 hemp *TM8* sequence): transgenic lines (in the lanes labelled 2-7: #9-1, #9-2, #8-1, #8-2, #6-1, #6-2). Lane 1, labelled M, is the DNA sizing ladder. The expected 117bp *TM8-*like transgene fragment was detected in all transformation lines, but not in WT plants, demonstrating integration in six independent individuals of the three lines, 6, 8 and 9, validating their suitability for phenotypic characterization. Part (b) shows RT-qPCR analysis of the *TM8-*like expression in wild-type and overexpression plants. *UBC* was used as an internal control, and data are presented as mean expression levels (95% CI), and tests of differences from the control using two-sided Wilcoxon rank-sum tests (*: *p* ≤ 0.05, ** *p* ≤ 0.01, ***: *p* ≤ 0.001). We show whole-flower phenotypes at anthesis of the controls (WT, left-hand column) and the three *TM8*-transformation lines (*pHG::TM8* #9-1 etc., as indicated), and dissected floral organs showing stamen defects. Scale bars = 0.6 or 0.4 mm. Wild-type flowers develop normal perianth structures with a single gynoecium, four long and two short stamens in well-defined verticils, whereas the transgenic lines’ flowers exhibit severe perianth suppression and abnormally shortened filaments. Parts s-v respectively show statistical tests of the differences in the stamen-to-pistil length ratio, stamen length, sepal length, and petal length between WT and the three *TM8*-transformation lines (two-sided Wilcoxon signed rank test).

### Dosage compensation

We analyzed dosage compensation of genes inferred to be X-specific (Table S12). The expression levels of these genes were compared directly between females (XX) and males (XY; see parts A and C of Table S15) or with their orthologs on the ancestral autosomal chr08 of *T. cannabina* (Table S15 parts B and D). At least 42% of such hemizygous hemp stratum S0 or S1 genes analysed during stage L2 appear to show near complete dosage compensation, and more than 32.6% exhibit partial dosage compensation (Fig. 6h and i, Table S16). In hops, Akagi et al.^18^ reported evidence for partial compensation of most genes in the old stratum. Given our different inferred strata (Fig. 3b), we re-analysed dosage compensation in hops. In leaf material from vegetative stages, we detected more genes with complete dosage compensation in S0 than S1, as expected (21.7 to 23.8% compensated genes, versus 16.7 to 20.6%, respectively), and slightly more with partial compensation (26.0 to 28.2% versus 25.0 to 26.5%, respectively; Fig. 6j, k and Table S16), confirming that complete and partial compensation are common in these plants.

### Genes within the Y-SLRs and their expression

93 hemp Y-SLR genes showed male-biased expression in all four developmental stages studied (Fig. 6b). All except one of these have homologs in *A. thaliana* (Table S17), and most also have X-linked alleles. Only 12 are Y-SLR specific (hemizygous, without X-linked alleles, which would guarantee male-biased expression); these genes might have duplicated onto the Y (as hemp and hop share no Y-specific genes, these 12 are probably hemp-specific additions). Male-biased expression of the other 81 Y-SLR genes (with X-linked gametologous alleles) suggests that higher expression from the Y than from the X alleles has evolved for many hemp SLR genes. Of these, 74 also have homologous gametolog pairs in hops, and 54 of them are also male-biased in hops (Table S18). Thus, at least these 54 SLR genes evolved higher expression from the Y than the X in the hemp-hop common ancestor, suggesting that higher expression was beneficial in males. In hops, we inferred a total of 69 Y-SLR specific genes, of which 20 are expressed only in male flowers, as expected. Nineteen of these 20 have *A. thaliana* homologs. Three were probably lost from the X chromosome (Table S19), suggesting that 17 were probably added to the hop Y.

## Discussion

### Expansion and contraction of sex-linked regions in the Cannabaceae

Deletions from the Y and repeat enrichment in pericentromeric regions probably both contribute to the length differences between the X and Y in hemp and hop. Y-linked regions are expected initially to expand due to TE accumulation, followed by degeneration and finally size reduction due to deletions (reviewed in ref. ^36^). Both the hemp and hop sex chromosomes consist largely of the old and highly and degenerated S0 stratum, which includes these species’ chromosome 10 pericentromeric regions (Fig. 2, Fig. S13, S14). In hemp, the Y is larger than the X, suggesting TE accumulation. In hops, however, the Y is smaller than its X counterpart, as in willow species^26,27^; 56.74 Mb less of the Y sequence corresponds to TEs, compared with the X, suggesting that the hop Y has undergone deletions, though expansion of the X-SLR cannot be excluded, as large expansions are documented to occur in plants and animals, with no evident pattern governing their occurrence, other than a tendency for pericentromeric regions to be involved^37,38^. Deletions are plausible in species with X/autosome balance systems, whose Y chromosomes are probably highly degenerated (see the Introduction), and the Y is not required for male determination and any ancestral male-determining factor must have been lost, though the Y may still carry genes essential for male development and function. The profoundly degenerated old in hemp and hop S0 Y stratum is consistent with the view that their X/A balance system may have evolved from an ancestral XY system following degeneration and the loss of a primary male-determining factor. This was only the last of several turnovers: dioecy first arose from a monoecious ancestor, probably with a two-gene system as in *Silene latifolia*^39^, later replaced via a turnover by a single-gene XY system, whose degeneration then yielded the present balance system. Each step overwrote the previous one, so the extant system cannot reveal how dioecy originally evolved from monoecy.

The hop X and Y pericentromeric regions have probably both become greatly expanded. The hemp and hop X-linked regions correspond with regions that recombine rarely in female genetic maps^40,41^, and both the X and Y haplotypes (not just the Y) have high densities of specific TE types, and low gene densities^18,20,22^ (Fig. S15), resembling the situations in *S. latifolia*^29^ and *Rumex hastatulus*^28^. In *C. papaya*, the small X- and Y-SLRs are also located near these chromosomes’ centromeres^42^. These regions may have been non-recombining before the evolution of the sex-determining loci of these species, allowing repetitive sequence accumulation and deletion, especially after Y-linkage evolves. As is usual for TE insertions^4^, most individual Y-linked insertions probably inserted recently, and thus independently in these two dioecious species after they split, though some may have become fixed in the Y chromosome population before the split.

### The diminution of PARs by recombination suppression and a new PAR in *C. sativa*

Another cause of expansion of SLRs is movement of the PAR boundary when part of an ancestral PAR becomes fully sex-linked, forming a new “evolutionary stratum”^8^. If a PAR has become physically small by this process, the sex chromosome pair may fail to segregate correctly. The “fragile Y hypothesis”^43^ suggests that natural selection favours fusion of an autosomal region onto such a PAR; if the added region recombines onto the other chromosomal homolog, as we confirm has occurred in hemp^22^, this would have increased the likelihood of correct segregation of the hemp pair, similarly to the X-added regions of the human XY pair^43–45^.

The suppression of recombination in both dioecious Cannabaceae species certainly affected non-pericentromeric regions of chromosome 10 that previously recombined frequently, as the terminal regions of the right-hand X arms still do in females^18^. However, it is uncertain whether crossing over ceased first in the pericentromeric or non-pericentromeric region. The gradual increase in Y-X divergence within the proposed S1 strata of hemp and hop with distance from the likely boundary with their much older S0 regions (Figs. 4 a and b and Fig. S12) is consistent with a steady expansion of recombination suppression towards the margins of the pericentromeric region, leading to progressively smaller PARs, as suggested in *S. latifolia*^46^. However, in *S. latifolia*, more recent evidence suggests that Y-linkage first evolved in a non-pericentromeric region corresponding to the X*q* arm that still recombines in females^29^, and that suppressed recombination spread in the opposite direction, eventually leading to complete crossover suppression in the pericentromeric region. In the hemp-hop ancestor, the right-hand arm of chromosome 10 might have been the first to stop recombining with the Y (Fig. 5e).

We next relate the findings in the two species to the different models that can potentially explain loss of Y-X recombination events. The very old hemp-hop system might seem unlikely to shed light on the loss of Y recombination, though the apparently gradual shrinkage of the PARs might support models involving Y-X sequence divergence inhibiting exchanges^47^, proliferation of transposable elements^48^, or “sheltering” of deleterious mutations in linkage disequilibrium (LD) with sex-determining loci (respectively reviewed in^49–51^). Arguing against these models, however, the PAR shrinkage at the S0 boundary did not involve a succession of small inversions, as required in the sheltering models^52^. The sheltering model also involves Y chromosome inversions, and we did detect such inversions. However, inversions of X-linked regions were also detected in hemp GRM assembly, and the late occurrence of the Y-linked ones suggests they may be a consequence, rather than the primary cause, of recombination suppression, at least in hemp, or might reflect the tendency of pericentromeric regions to undergo rearrangements.

In a system such as *S. latifolia*, with actively maleness-promoting Y-linked genes^39^, changes in Y-X recombination could reflect suppression to prevent recombination between alleles with sexually antagonistic effects during the initial evolution of a Y-linked region involving mutations in two or more genes that occasionally recombined^53^. A similar process could also occur in an X-autosome balance system. The cluster of candidate sex-determining genes in a physically small region of the hemp X (Fig. 6c) might have evolved in this way, though it is not known whether these genes interact in the manner required to evolve such a “supergene”. Filatov^46^ suggested that translocations onto chromosome ends, such as the one that extended the hemp PAR (Fig. 1c), could suppress recombination by moving terminal regions to internal positions. However, this is unlikely to produce complete Y-linkage or a new S1 stratum, because pericentromeric regions often occasionally cross over, as inferred in *Spinacia*^54^ and willows^26,55^.

Another possibility is therefore that, as argued for *S. latifolia*, the PAR boundary could be “fuzzy”^46,56^ and not sharply defined (for example by the breakpoint of an inversion). One possible cause of such a situation is that the PAR boundary can differ between individuals of one species, as in papaya^57^. The S0 boundary appears very similar in our study and all previous ones, involving several different strains of both hemp and hop, making this unlikely. More likely, the probability of recombination changes in this boundary region, but is never high. As noted above, pericentromeric regions typically exhibit recombination gradients (for example in *Drosophila* and *Solanum* species^24,25^). This situation could allow enough linkage disequilibrium to accumulate sequence differences and repetitive elements over evolutionary time, similar to the localized divergence seen near fungal mating-type loci^58–60^.

### Candidate genes for sex determination and sexual dimorphism in the hemp and hop

The identification of sex-determining genes is difficult in X-autosome balance systems, as X-linked regions generally include many genes. The hemp and hop X chromosome S0 stratum carry well over 1,000 annotated protein-coding genes (Table 3). However, these genes are in recombining regions, and genetic studies are possible, unlike Y-linked factors, and studies of the genetics of monoecious mutants in hemp have promise for narrowing down the possible X-linked genes^21,61^. On the other hand, if much of the differential region of the X is pericentromeric, the recombination rate may be low, and resolution may be coarse. Furthermore, the expression of sex-determining factors in such regions may be affected by nearby repetitive sequences^59,60^, and they may be non-coding sequences^62,63^, and therefore difficult to detect.

The only well-studied systems, in *Drosophila* and *Caenorhabditis*, involve X-linked factors controlling expression of multiple downstream genes that initiate either the male of the female developmental pathways, which then control expression of downstream genes that carry out those developmental programmes^2^. We propose calling the two types of upstream sex-determining genes the initial sex-determining “trigger”, and “sex-commitment factors”, respectively, to distinguish them from the large set of downstream “sex-development” genes. As any of the two kinds of downstream genes might also include X-linked ones, it will be difficult to distinguish the initiating “trigger” gene(s) involving X chromosome dosage, solely by sequencing. However, sequencing and population genomic association studies (in the present study and prior work which our study confirms) have now defined the old sex-linked region in which they should be located, and this region indeed includes multiple genes that satisfy two important criteria, that they are female-biased expressed during flower development, and lack Y gametologs (consistent with involvement in a dosage-sensitive counting function, but also, of course, with Y degeneration).

The results for expression in genetic female and male hemp with experimentally induced sex changes (Fig. 6e and f) suggest that *TM8* is a strong candidate for involvement in the ethylene-sensitive dosage mechanism in hemp. Its highly female-biased expression suggests that (as expected under the model for the evolution of such a system^2^), may have evolved a male-specific decrease in expression, and/or a female-specific increase, leading to inhibition of male development. *TM8* may act together with, or function downstream of, previously reported sex-determining genes (*ACS*, *REM16*, *KAN4*, and *EXER*). In a balance system, sex determination depends on the dosage ratio of a sex-determining “trigger”, whose precise female/male expression ratio will be crucial^64^. Downstream genes may exhibit much larger expression changes, under trans-acting effects of the upstream trigger^65,66^. Consistent with our observed much higher expression of the *TM8* gene in females than males (log2(F/M) > 3), this gene acts upstream of *AP3* and *PI* in tomato^35^. The expression of *TM8* supressed the stamens, petals, and sepals in our transgenic *A. thaliana* lines (Fig. 7), suggesting that *TM8* not only suppresses male development but also exerts a sexually dimorphic effect.

## Materials and methods

### Plant materials

We collected fresh leaves, flowers, stems, and roots from *C. sativa* (male, CT2024, Huo Ma), *H. lupulus* (male, HL00419, Common hop from Germany), and *T. cannabina* (TC2024), which were immediately frozen in liquid nitrogen and stored at −80°C for genome assembly and transcriptome sequencing. For re-sequencing analyses aimed at identifying SLRs, we collected 30 individuals of each species (15 of each sex). All individuals were grown under identical environmental conditions at Chenshan Botanical Garden before sample collection. All *C. sativa* were from a population in the Chenshan Botanical Garden (Shanghai, China). For *H. lupulus*, eleven female plants were from cultivated populations in Xinjiang, China, and four female and fifteen male plants were grown from seeds obtained from Germany.

Transcriptome data were downloaded from male and female *C. sativa* individuals, from various developmental stages, including vegetative, pre-flowering tissues (Table S14)^31^. Additionally, we collected male and female *C. sativa* flowers at two stages (M6 and F7) defined by Shi et al. (2024)^67^ for transcriptome sequencing (Table S14). These two flowering stages (M6 and F7) were also studied in *H. lupulus*, and we used the same terminology. To test whether *TM8* is regulated by ethylene, we downloaded datasets of ethephon-induced female flowers, and silver thiosulfate (STS)-induced male flowers, and their controls^32,33^. For our dosage compensation analysis, we also sequenced mRNA from young leaves of *H. lupulus* and *T. cannabina*. Table S20 details the individuals and tissues used for sequencing.

### Library construction and genome sequencing

Fresh leaves of *C. sativa*, *H. lupulus*, and *T. cannabina* were collected from the Chenshan Botanical Garden for genome sequencing. For Illumina PCR-free sequencing, total genomic DNA was extracted from the samples using the Qiagen DNeasy Plant Mini Kit (Qiagen), and sequencing libraries were constructed with the Illumina TruSeq DNA PCR-Free Library Preparation Kit (Illumina). After quality assessment on the Agilent Bioanalyzer 2100 system, the libraries were subjected to high-throughput sequencing on the Illumina NovaSeq 6000 platform by Beijing Novogene Bioinformatics Technology (hereinafter referred to as Novogene).

For Hi-C sequencing, genomic DNA was extracted using the CTAB method^68^. Fresh leaves from three samples were fixed in 4% formaldehyde in MS buffer, and cross-linked DNA was isolated from the cell nuclei. For library preparation, DNA was digested with the restriction enzyme DpnII. The resulting fragments were biotinylated, purified, ligated, and then sequenced. The Hi-C library was sequenced on the Illumina Hiseq X Ten platform by Novogene.

For HiFi single-molecule real-time sequencing, HiFi libraries with an insert size of 15 kb were prepared using the SMRTbell Express Template Prep Kit 2.0. DNA was fragmented using the Diagenode Megaruptor system, followed by concentration with AMPure PB Beads and library size selection using the BluePippin system. Final sequencing was performed on the PacBio Sequel Revio platform.

### Genome assembly

PacBio HiFi reads were generated using the CCS software (https://github.com/PacificBiosciences/ccs), and contig assembly was performed by combining PacBio HiFi reads with Hi-C reads using hifiasm v0.19.8-r602^69^. Subsequently, Hi-C-assisted manual correction and scaffolding were conducted using Juicer v.1.5.6^70^ and 3d-DNA pipeline v180922^71^, followed by detailed manual adjustments using Juicebox v1.11.08^72^, ultimately generating chromosomal framework. Gaps in the assembly were further optimized using quarTeT v4.0^73^ based on HiFi reads. To evaluate telomere integrity, the presence of terminal telomeric repeats was verified by identifying the characteristic (TTTAGGG)n sequence. Genome assembly completeness was subsequently assessed using BUSCO v.5.3.2 based on the embryophyta_odb10 database. Chloroplast (Cp) and mitochondrial (Mt) genomes were separately assembled using GetOrganelle v1.7.5^74^. All genome assemblies included two haplotypes (*a* and *b*). The chromosome numbering of *C. sativa* was based on the existing CBDRx (cs10, PRJEB29284) reference^17^, while the chromosome numbering of the *H. lupulus* was reordered and oriented according to the synteny with the *C. sativa* assembly in this study. The chromosome numbers of *T. cannabina* were assigned in descending order based on chromosome length.

### Annotation of genes and repetitive sequences

We used the same method to annotate the genes and repetitive sequences of the three genome assemblies. The EDTA v1.9.9 (parameters: --sensitive 1 --anno 1)^75^ was used to identify transposable elements *de novo*, which generated a TE library. The RepeatMasker (http://www.repeatmasker.org/RepeatMasker/) was then employed to identify repetitive regions within the genomes.

For gene annotation, we employed the MAKER2 pipeline^76^, which integrates *de novo* predictions, transcriptome evidence, and protein homology-based approaches to annotate the repeat-masked assemblies. Protein-coding genes were *ab initio* predicted using AUGUSTUS v.3.5.0^77^ and SNAP^78^. For homology-based gene annotation, we utilized publicly available protein sequences from 12 species (Table S21), comprising a total of 328,402 sequences, as homologous evidence for the gene annotation. For transcriptome-based prediction, we combined two methods for transcriptome assembly. First, we performed *de novo* assembly using Trinity v.2.0.6^79^; then, we mapped mRNA reads to the reference genomes using Hisat2 v.2.1.0^80^ and assembled them with StringTie v.2.1.5^81^. Finally, EvidenceModeler^82^ was used to generate consistent gene annotations. To prevent the inclusion of TE-encoded regions, TE protein domains were identified across the genome using Tesorter^83^ and these regions were subsequently masked using EvidenceModeler. Given the larger size of the *H. lupulus* assembly, we removed low-confidence annotations and transposable element genes from the *H. lupulus* assemblies, before aligning the annotated protein sequences to the transcript and homologous protein data using BLAT^84^, and retaining only those with >80 % coverage and >95 % identity with the transcript evidence or >35 % identity with the homologous protein.

Functional annotation of the predicted genes was performed through sequence alignment against the Swiss_Prot, TrEMBL, NR, *Arabidopsis thaliana*, and InterPro protein databases using Diamond v0.9.24^85^. Gene Ontology (GO) terms and KEGG pathway assignments were subsequently generated via eggNOG-Mapper^86^. Finally, we annotated tRNA genes using tRNAscan-SE^87^, rRNA genes using barrnap v0.9 (https://github.com/tseemann/barrnap), and non-coding RNAs (ncRNAs) through sequence alignment with the Rfam database via RfamScan v14.2^88^. In hemp, we defined the pericentromeric regions of the X and Y chromosomes by integrating gene and TE densities with reference to the centromere positions previously determined via karyotype analysis^89^. In hop, the centromeres were located based on known centromeric repeat sequences, Saaz CRM1 at the X and Y centromeres, and also and HuluTR120 at the Y one^90^.

### Annotation of full-length LTR-RTs and estimation of insertion times

In the assembled genomes of the three species, we annotated full-length long terminal repeat retrotransposons (LTR-RTs) and estimated their insertion times following the method outlined by Xu et al. ^91^. We performed *de novo* prediction of full-length LTR-RTs using Ltrharvest^92^ and Ltrdigest^93^. The predicted LTR-RTs were then extracted and aligned with the Gag-Pol protein sequences from the REXdb database^94^. To calculate the insertion time of the full-length LTR-RTs, we first aligned the inserted LTR-RTs using Mafft^95^ and estimated the divergence between the 5’ and 3’-LTRs. The divergence values were then corrected for saturation using Kimura’s 2-parameter method^96^, and the insertion time was estimated using a mutation rate of 1×10^-9^ ^22^. For the full-length LTR-Gypsy elements annotated in *C. sativa* and *H. lupulus*, we performed clustering analysis using the cd-hit-est^97^ with the c = 0.9 (>90% sequence identity) option.

### Identification of the sex-linked regions

Total genomic DNA was isolated from leaves of *C. sativa* and *H. lupulus* using the Qiagen DNeasy Plant Mini Kit (Qiagen, Valencia, CA, USA) following the manufacturer instructions. Paired-end whole-genome re-sequencing libraries were constructed and sequenced by Novogene. Raw reads were quality-filtered and adapter-trimmed using Fastp v0.23.2^98^ with parameters “-cut_tail -n_base_limit 3 -length_required 60 -correction”. The reads were aligned to the haplotypes *a* and *b* of *C. sativa* and *H. lupulus*’s genome assemblies, separately, using BWA-MEM algorithm of BWA v0.7.12^99^. High-quality SNPs were filtered and selected through GATK v 4.4.0.0 and VCFtools^100^, with exclusion criteria applied to: (i) sites exceeding twice the mean coverage depth, (ii) non-biallelic SNPs, and (iii) SNPs with >10% missing data or minor allele frequency <5%. LD pruning of SNPs was conducted in PLINK v1.9^101^ (parameters: --indep-pairwise 50 10 0.2) to prepare the dataset for population structure analysis. Ancestral proportions for hemp and hop were then estimated using ADMIXTURE v1.3.0^102^ with K values ranging from 1 to 10. The optimal K was selected by identifying the model with the minimum cross-validation (CV) error.

To identify two species’ SLRs, we integrated three approaches: CQ, F_ST_, and Y-specific k-mers (Y-mer) density. First, we calculated CQ values across 50-kb non-overlapping windows using CQ-calculate.pl^103^, under stringent alignment criteria requiring perfect matches. In species with XX (female) and XY (male) sex chromosomes, CQ values approximately 2 indicate X-linked regions with a 2:1 female-to-male copy ratio, while values approaching 0 represent Y-specific sequences absent in females (sequences perfectly matching consistently Y-specific sequences must be absent in females; however, Y-linked sequences that do not differ from their X-linked alleles, or are not fixed for such differences, are not detected). Autosomal and PAR sequences, being equally represented in both sexes, typically yield CQ values near 1. Second, we calculated weighted F_ST_ values between male and female populations in 100-kb overlapping genomic windows. Due to the rearrangements and size differences between X- and Y-linked regions, F_ST_ was plotted separately for each haplotype assembly. Third, we identified Y-specific 21-mers via Jellyfish v1.2.1^104^ and mapped them to both assemblies using BWA-MEM^105^. These sex-specific regions were localized based on high-density k-mer clusters across 50-kb sliding windows. Finally, we determined the most plausible SLRs for each species by integrating CQ and F_ST_, Y-mer density, and the positions of inversions identified between the X and Y haplotypes. A changepoint package^106^ was used to detect regions where the CQ, F_ST_ and Y-mer density values change significantly.

### Synteny analysis

For synteny analysis, syntenic protein-coding gene pairs of *C. sativa*, *H. lupulus* and *T. cannabina* were identified with JCVI (Python version of MCscan)^107^ using the “jcvi.compara.catalog ortholog” command, followed by synteny visualization using the “jcvi.graphics.synteny” command. The same method was also used for the collinearity analysis between sex chromosomes of *C. sativa*, *H. lupulus*, and *H. japonicus* ^18^, and autosome of *T. cannabina* chr08.

### Analysis of evolutionary strata

Evolutionary strata were classified based on the distribution of synonymous site divergence (*K*_S_) values, and the topologies of single-copy one-to-one orthologs (SCOs) following the approach previously used in other studies of sex linkage^108^. We calculated *K*_S_ values of these orthologs within the chromosome 10 X- and Y-SLRs of both species and chromosome 10 Xs of the two species, using the yn00 function in the PAML package^109^. Such gametologous gene pairs within the X- and Y-SLRs were identified using OrthoFinder^110^ under stringent criteria: exclusion of gene pairs (i) with amino acid sequence identity <70%, and (ii) exhibiting *K*_S_ values >1, as previously described^111^. The syntenic region of *T. cannabina* chr08 was used as the ancestral state of the sex chromosomes (Fig. 1a, c).

To identify SCOs for phylogenetic inferences, multiple sequence alignment was performed using MAGUS^112^, followed by gene tree inference with IQ-TREE^113^, using amino acid sequences, as the outgroup species is a distant relative. The topologies of gene trees for SCOs across the whole genomes of *H. lupulus*, *C. sativa*, and *T. cannabina*, were used to estimate a phylogenetic tree among the three species using ASTRAL v. 5.7.8^114^. Gene tree topologies using the same outgroup were also used to detect SCOs that have been fully sex-linked regions since before the divergence of *C. sativa* and *H. lupulus* (the most ancient evolutionary strata). To assess the possibility of recombination suppression for younger and old strata in *C. sativa* and *H. lupulus*, we generated topologies based on SCOs derived from separate sets of lines for each species. The *C. sativa* dataset included the X and Y assemblies generated in this study (Chinese Huo Ma) as well as publicly available X and Y assemblies (AH3M, KOMP, GRM, and BCM)^20^. The *H. lupulus* dataset included the German common hop X and Y assemblies (this study) and the British cultivar Fuggle X and Y assemblies (the *H. lupulus* “10-12” assembly described in Akagi et al^18^, L. Horáková, J. Patzak, R. Hobza and T. Akagi, pers. comm.). Analyses of younger strata employed reciprocal outgroups: *H. lupulus* X (excluding S0) for *C. sativa* and *C. sativa* X (excluding S0) for *H. lupulus*. In contrast, older strata were identified using *T. cannabina* chr08 as the universal outgroup.

### Inference of X- and Y-specific genes and estimates of gene losses from the Y

We identified X/Y-SLR specific genes in our two assemblies based on BLASTP^115^: genes within the X-SLR showing no hits in the Y-SLR were classified as potentially X-SLR specific, and vice versa for potentially Y-SLR specific genes. To test for consistently X- and Y-specific genes in each species, we tested for presence in other available phased sex chromosomes of the same species or outgroups. For hemp, we compared the sequences with four other hemp assemblies (AH3M, KOMP, GRM, and BCM)^20^, while for *H. lupulus*, we used Akagi et al.’s *H. lupulus* genome “10-12”^18^. Such inferences are tentative, as phasing may not always be complete. Also, as different gene annotation methods were used, genes that appear specific in our assemblies may not have homologous protein-coding genes in other annotated assemblies, and DNA sequence alignments detected by BLASTN might therefore not be truly X- or Y-specific (Table S12).

Using these tentative inferences, we employed three methods to categorize the inferred X/Y-SLR specific genes as additions or losses: (i) gene counts on the X and Y assemblies of just the two new dioecious species’ sequences: supposedly X-specific genes apparently absent from the Y were identified as Y-SLR losses, and a similar criterion was used to identify X-SLR losses; (ii) presence on the homologous chromosome of the outgroup species, *T. cannabina* chr08: *C. sativa* or *H. lupulus* inferred X-SLR specific genes with detectable BLASTP hits in the outgroup were classified as Y-SLR losses, while those lacking hits were defined as X-SLR additions. Similar criteria were applied to Y-SLR specific genes; (iii) genes consistently X- or Y-specific based on all available phased sex chromosomes and the results of (ii). Using the three methods described above, we calculated the percentage of ancestral genes lost separately for each method within each region: inferred gene losses in X or Y-SLR / (inferred gene losses on the X-SLR + inferred gene losses on the Y-SLR + shared genes). In each dioecious species, the genes that are homologous between X-SLR and Y-SLR are defined as shared genes within each region. We also employed BLATSP to identify duplicated genes within the X- and Y-SLRs. The percentage of duplicated genes was calculated as: duplicated genes / total genes.

### Gene expression

Total RNA was extracted from male and female flowers of *C. sativa* and *H. lupulus*, as well as young leaves of *H. lupulus* and *T. cannabina* using Plant RNA Purification Reagent (Invitrogen). Three biological replicates for each sample were used in the analysis. RNA-Seq libraries were prepared using the TruSeq RNA Sample Preparation Kit and sequenced on the Illumina Novaseq 6000 platform by Novogene.

Raw RNA-Seq reads were quality-filtered using FASTP v.0.23.2. Cleaned reads were independently mapped to their respective assembled reference genome haplotypes using HISAT2 v2.1.0^80^, and gene counts were assigned using FeatureCounts v.2.0.1^116^. Non-expressed genes (defined as genes with zero counts across all samples, excluding non-coding RNAs) were removed. Expression differences between male and female groups were analysed using the DESeq2 R package v.1.16.1^117^. Differentially expressed genes (DEGs) were classified based on two criteria: (i) adjusted *P*-value < 0.05 (Padj) and (ii) absolute log2FoldChange > 1. Dosage compensation was evaluated using transcriptomic data from young leaves via two distinct approaches: (i) the female-to-male ratio of X-SLR-specific genes; and (ii) the female/outgroup ratios (FO) and male/outgroup (MO) ratios for single-copy orthologs between hop/hemp X-SLR-specific genes and their autosomal orthologs in *T. cannabina* chr08a, and their comparison (e.g., FO/MO) was used to assess dosage compensation. Here, *T. cannabina* chr08a serves as an outgroup representing the ancestral chromosomal state, allowing us to infer the putative ancestral expression levels of X-SLR-linked genes prior to the divergence of hemp and hop.

### Construction of the co-expression network

A signed co-expression network of differentially expressed genes (DEGs) across three developmental stages (L4F-L4M, L9F-L4M, and F7F-F6M) in *C. sativa* was constructed using the Weighted Gene Co-expression Network Analysis (WGCNA) package^118^, and the scale-free topology characteristics of the network under different soft-thresholds were evaluated using the pickSoftThreshold function, which yielded a value of 8, with a scale-free model fitting index (r^2^) of approximately 0.75. Co-expression modules were identified using the package’s Dynamic Tree Cut method, with a minimum module size of 50, and the connectivity between genes was evaluated based on the topological overlap matrix (TOM). Pearson’s correlation coefficients between genes were calculated and converted into adjacency matrix weights via a power function to construct the weighted network.

### Generation of *TM8*-overexpressing *Arabidopsis* plants

The *TM8*-encoding cDNA (gene ID: Casat10Xg0323800) was cloned into the plant expression vector pHG. Cloning utilized the restriction sites *BamH*I and *Pst*I, engineered into the pHG vector polylinker that driven by the Cauliflower Mosaic Virus (CaMV 35S) promoter. *Arabidopsis thaliana* Columbia-0 (Col-0) wild-type plants were grown under conditions: 16/8-h light/dark photoperiod at 21-23 °C, with white LED light. The recombinant *pHG::TM8* plasmid was introduced into *Agrobacterium tumefaciens* strain GV3101 using the freeze-thaw transformation method. Subsequently, floral transformation of the wild-type *Arabidopsis* plants was performed via the *Agrobacterium*-mediated floral dip method^119^. Harvested T1 seeds were surface-sterilized, stratified and selected on half-strength Murashige and Skoog Medium (1/2 MS) containing 30 μg/mL hygromycin B (Hyg). Resistant T1 seedlings were transferred to soil and allowed to set seed (T2). T2 seeds from independent transgenic lines were sterilized, germinated, and re-screened on Hyg-containing 1/2 MS medium to identify positive lines. The positive lines of T2 plant and concurrently grown, age-matched wild-type Col-0 plants were cultivated under identical conditions. Floral phenotypes of T2 plants and wild-type controls were compared at flowering maturity using a stereomicroscope.

To validate that the lines were transgenic, rosette leaves were collected from controls (termed wild-type or WT) and six independent *pHG::TM8* T2 line flowering individuals. Genomic DNA was isolated using the Plant Genomic DNA Kit (TIANGEN, BEIING, DP305-02) following the manufacturer’s protocol. PCR amplification was performed in 25μL reactions containing: 12.5μL of 2x Taq Plus Master Mix (Vazyme, Cat# P212-01), 1.0 μ L each of forward/reverse primers (10 μ M; see Table S22 for sequences) and 8.0μL template DNA. Nuclease-free H_2_O was added to adjust the final volume to 25μL. Thermal cycling conditions: initial denaturation at 95°C for 3 minutes; 34 cycles of 95°C/15 seconds, 46°C/20 seconds, 72°C/30 seconds; final extension at 72 ° C for 10 minutes. Quantification of *TM8-*like transcript levels in transgenic overexpression lines was performed by real-time quantitative polymerase chain reaction (RT-qPCR) analysis using *Ubiquitin-conjugating enzyme* (*UBC*) as the internal reference gene. Total RNA was extracted from *Arabidopsis* leaves and flower following the FastPure Universal Plant Total RNA Isolation Kit (Vazyme, Cat# RC411-01) and the RNA was reverse transcribed into cDNA using the Vazyme R323-01 Kit. RT-qPCR was performed using TB Green Premix Ex Taq on an Applied Biosystems StepOnePlus system, with relative quantification determined via the 2^-ΔΔCt^ method. All experiments were independently repeated at least three times.

## Acknowledgements

This study was financially supported by the National Natural Science Foundation of China (grant nos. 32171813 and 32170336) and Special Fund for Scientific Research of Shanghai Landscaping & City Appearance Administrative Bureau (grant nos. G252403, G262413, G232403, and G242417). We are grateful to Zhi-Qing Xue, Yan-Fei Mao, Guang-Nan Gong, Shuai-Jie Wei, Rui-Yan Song, Xing-Hui Li, Alex Harkess, Lucie Horáková, Josef Patzak, Roman Hobza and Takashi Akagi for their kind help during the preparation of our paper.

## Author contributions

Yi Wang, JD and LH planned and designed the research; Yi Wang, LYL, LH, RGZ, YLZ, SFL and ZYZ analyzed the data; Yi Wang, LH, EH, WJG, ZXZ and DC wrote the paper.

## Data availability

The sequencing data used in this study, including data for genome assembly and annotation, resequencing, and transcriptome data, are available for download from the National Genomics Data Center (NGDC) under the GSA accession number CRA024961. The genome assembly and annotation can be downloaded from the NGDC under the BioProject accession number: PRJCA038921.

## Supporting Information

Table S1: Sequencing statistics of WGS-HiFi, WGS-Illumina paired-end sequences, Hi-C and RNA-Seq datasets of *C. sativa*, *H. lupulus* and *T. cannabina*.

Table S2: Sequencing data mapping ratios to genome and coverage percentage statistics.

Table S3: Statistics of the genome assemblies of *C. sativa*, *H. lupulus* and *T. cannabina*.

**Table S4:** Summary of repeat content in the genomes of *C. sativa*, *H. lupulus* and *T. cannabina*.

Table S5: Estimated numbers of sequences in the *a* and *b* haplotypes of the chromosomes of *C. sativa*, *H. lupulus* and *T. cannabina*.

Table S6: Summary of whole genome re-sequencing data from 30 *C. sativa* samples.

**Table S7:** Summary of whole genome re-sequencing data from 30 *H. lupulus* samples.

**Table S8:** Summary of mapping results of 30 samples of *C. sativa* using haplotype *a* and *b* of *C. sativa* as reference.

Table S9: Summary of mapping results of 30 samples of *H. lupulus* using haplotype *a* and *b* of *H. lupulus* as reference.

Table S10: Numbers of single-copy orthologous genes (SCOs) supporting each gene-tree topology across the sex chromosomes of hemp and hop.

Table S11: Gene ID sets of single-copy orthologs (SCOs) supporting topologies I-IV.

**Table S12:** Summary of PAR, X-SLR and Y-SLR specific genes and shared genes across phased genome assemblies.

Table S13: Gene duplication IDs in the X-SLR and Y-SLR of both *C. sativa* and *H. lupulus*.

Table S14: Expression estimates based on transcript counts of newly identified candidate sex-determining genes across developmental stages in *C. sativa* and *H. lupulus*.

Table S15: Gene IDs of five sex-determining candidates in available X assemblies of *C. sativa* and *H. lupulus*.

Table S16: Results of tests for dosage compensation for individual X-SLR-specific genes assigned to the S0 and S1 strata of *C. sativa* and *H. lupulus*.

Table S17: Male-biased expression of 93 genes across four developmental stages in the Y-SLR of *C. sativa*.

Table S18: List of 54 male-biased genes from *H. lupulus* Y-SLR that are homologous to male-biased genes shared across the four-stage transcriptome datasets of *C. sativa*.

**Table S19:** Expression of 20 specific genes in the Y-SLR of *H. lupulus*.

Table S20: Details of plant materials used for this study.

Table S21: Details of 12 species used as references for homology-based gene annotation.

Table S22: Primer sequences used for this research.

Figure S1: Population structure analysis of re-sequenced individuals of *C. sativa* and *H. lupulus* used for sex-linked region analysis.

Figure S2: Y-mers distribution of *C. sativa* and *H. lupulus* haplotypes *a* and *b*.

**Figure S3**: F_ST_ values between the sexes for 100-kb overlapping windows of the *C. sativa* haplotype *a* in 10-kb windows.

Figure S4: F_ST_ values between the sexes for 100-kb overlapping windows of the *C. sativa* haplotype *b* in 10-kb windows.

Figure S5: Chromosome quotients (CQ) in 50-kb nonoverlapping windows of *C. sativa*.

**Figure S6**: F_ST_ values between the sexes for 100-kb overlapping windows of the *H. lupulus* haplotype *a* in 10-kb windows.

Figure S7: F_ST_ values between the sexes for 100-kb overlapping windows of the *H. lupulus* haplotype *b* in 10-kb windows.

Figure S8: Chromosome quotients (CQ) in 50-kb nonoverlapping windows of *H. lupulus*.

Figure S9: Synteny analysis of chr04 and chr10X in *H. lupulus*, chr10X in *C. sativa*, and chr01, chr08, and chr10 in *T. cannabina*.

Figure S10: Inference of pericentromeric regions in *T. cannabina* chr01 and chr10.

Figure S11: Synteny analysis of the chr10X and chr10Y assemblies of *H. lupulus* and *C. sativa*.

Figure S12: Full *Ks* distribution corresponding to Fig. 4a and b.

Figure S13: Prediction of the centromeric region of sex chromosomes in *C. sativa*.

**Figure S14:** Centromere positions identified based on the centromeric sequences SaazCRM1 and HuluTR120 on *H. lupulus* X and Y chromosomes.

Figure S15: Density of different TE types on sex chromosomes in *C. sativa* and *H. lupulus*.

Figure S16: Divergence of TM8, EXER, ACS, REM16, and KAN4 in C. sativa, H. lupulus and T. cannabina.

Figure S17: Comparative analysis of the *TM8* protein-coding sequence domains in *C. sativa* and *H. lupulus*.

