## Supplementary Figures for "X-A balance sex-determining system in hemp and hop: investigation of recombination suppression and candidate X-linked genetic sex-determining factors"

### Figure S1

Population structure analysis of our re-sequenced individuals of (a) *C. sativa* and (b) *H. lupulus* used for sex-linked region analysis. In the hop sample, red indicates plants from Xinjiang (which are female), and blue plants (all of which are male) and four red-blue plants (females) from Germany. The analysis did not suggest different population sources for individuals in the hemp sample.

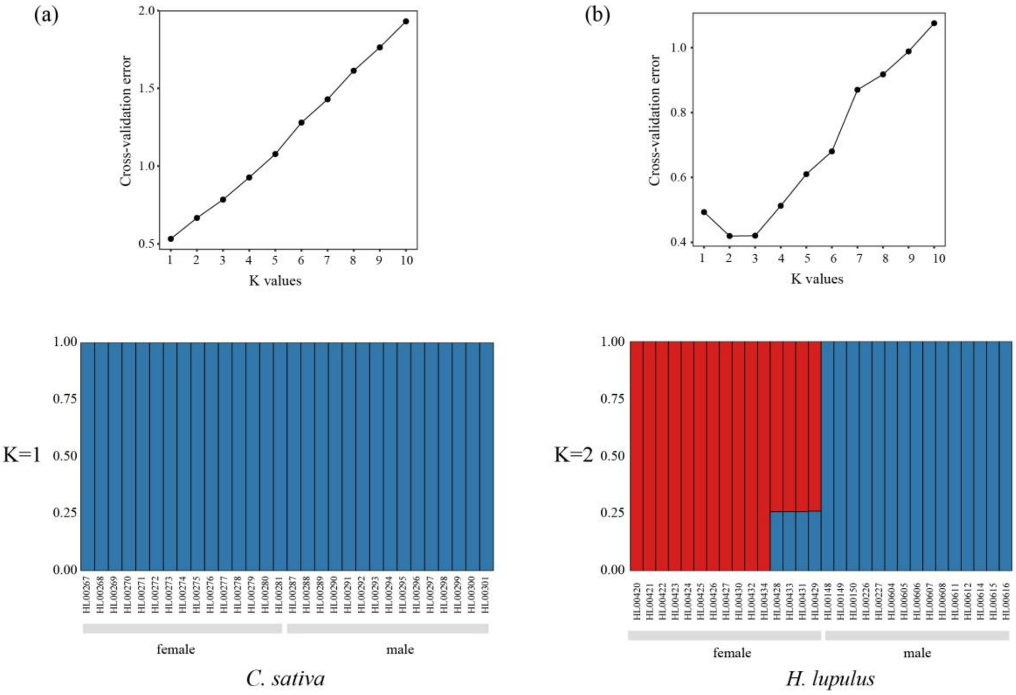

### Figure S2

Y-mers distribution of *C. sativa* and *H. lupulus* haplotypes *a* and *b*.

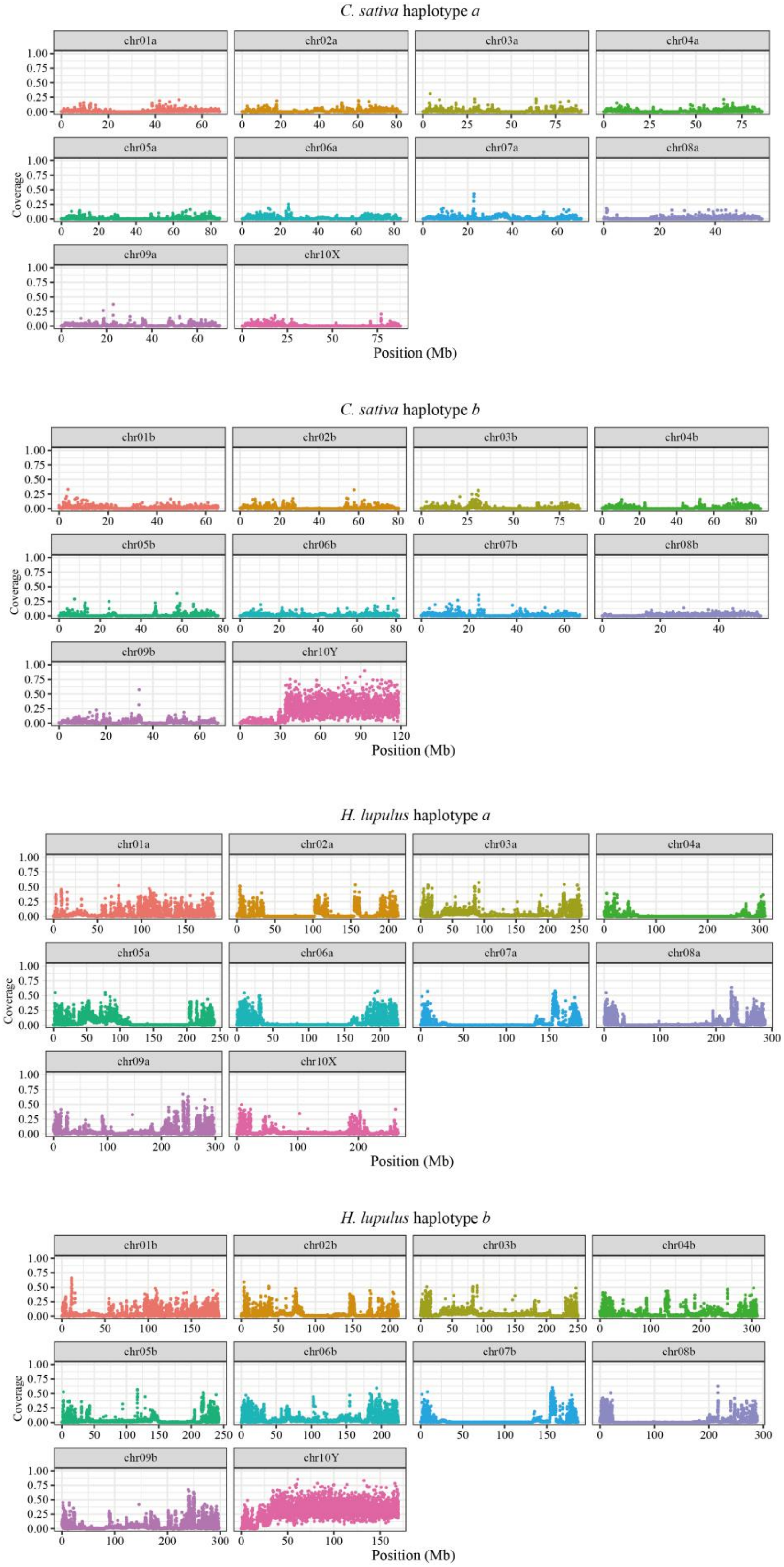

### Figure S3

$F_{ST}$ values between the sexes for 100-kb overlapping windows of the *C. sativa* haplotype *a* of all chromosomes in 10-kb windows.

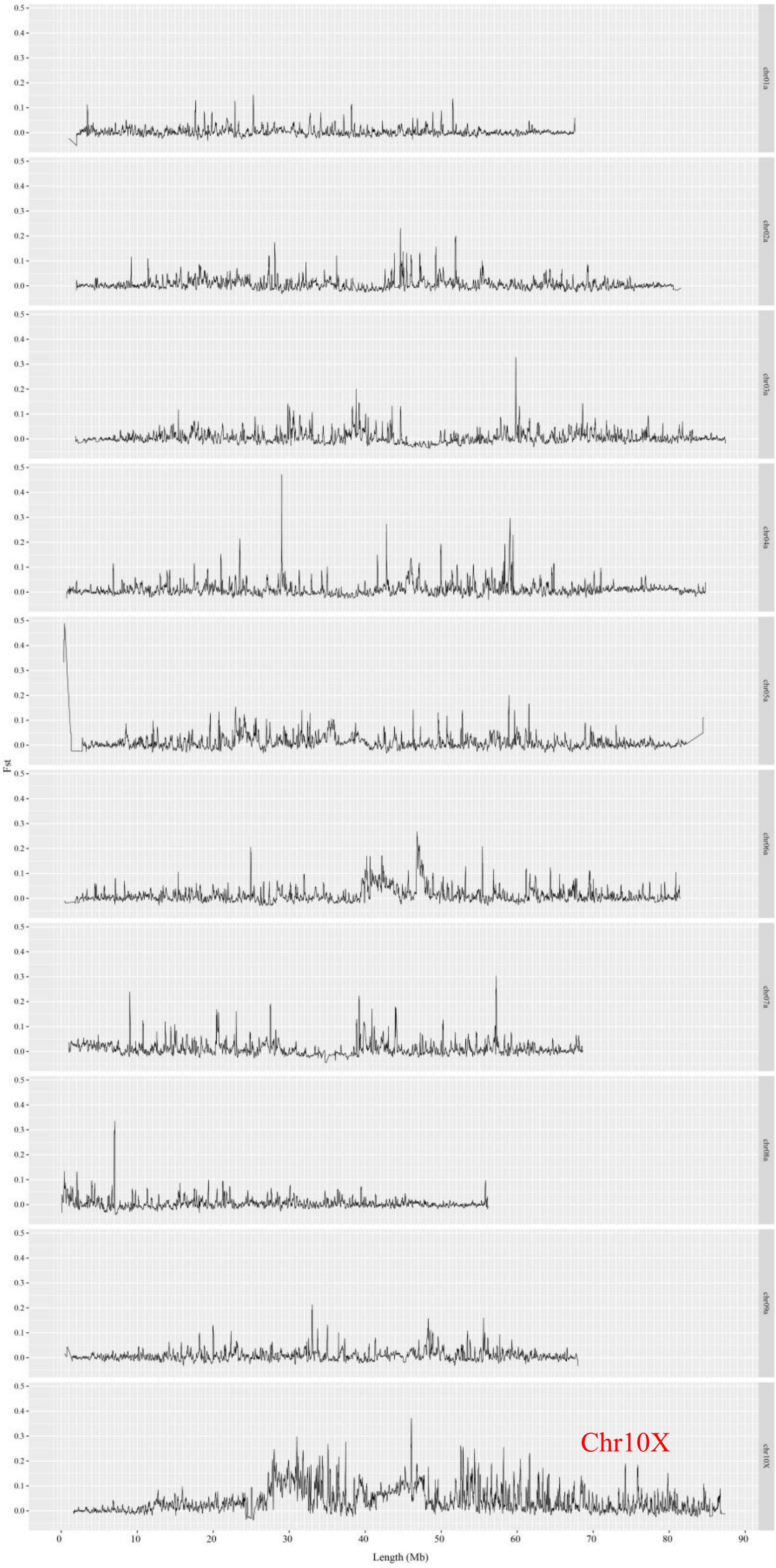

### Figure S4

$F_{ST}$ values between the sexes for 100-kb overlapping windows of the *C. sativa* haplotype *b* in 10-kb windows, for all chromosomes.

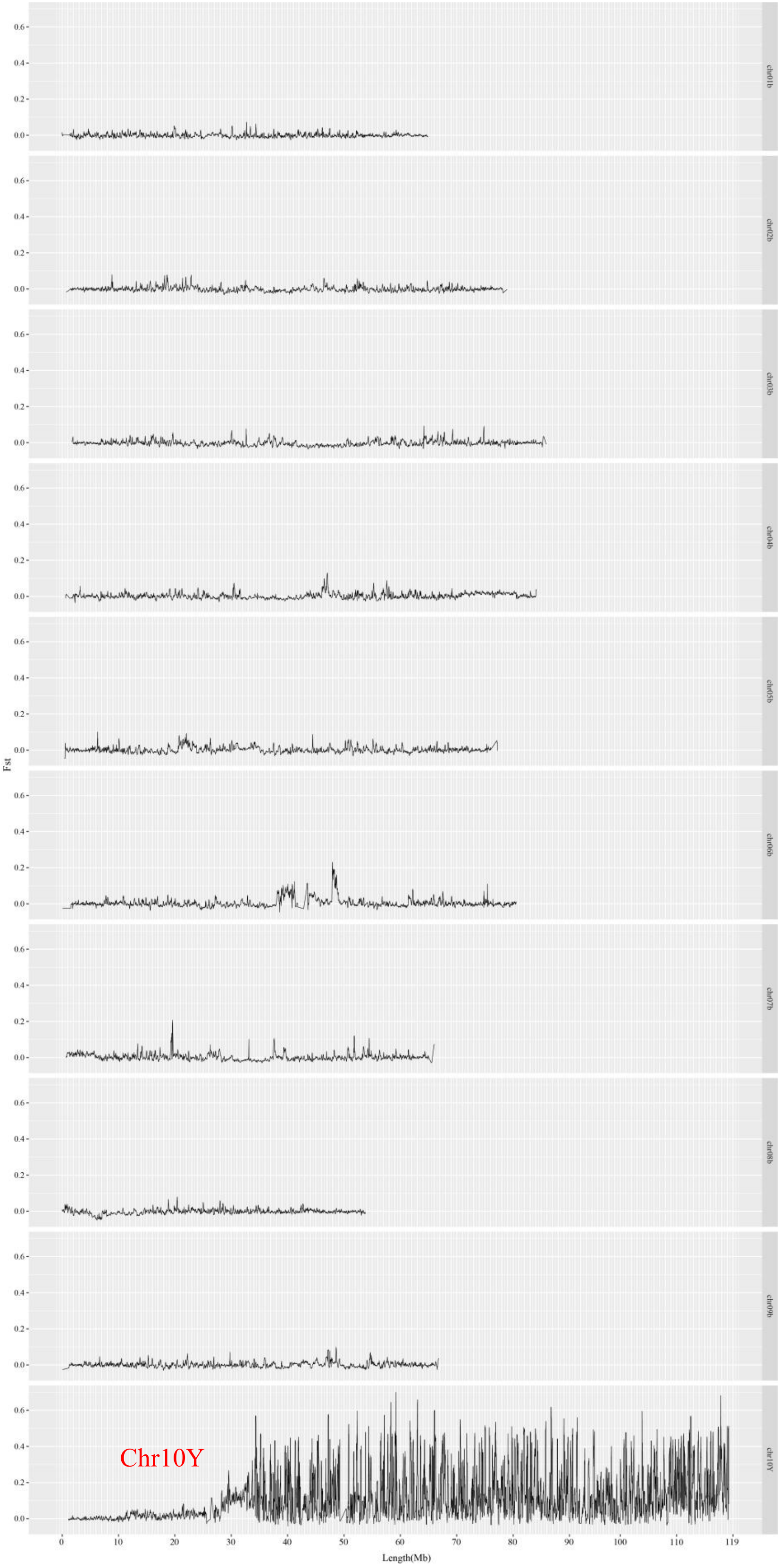

### Figure S5

Chromosome quotients (CQ) in 50-kb nonoverlapping windows of *C. sativa*.

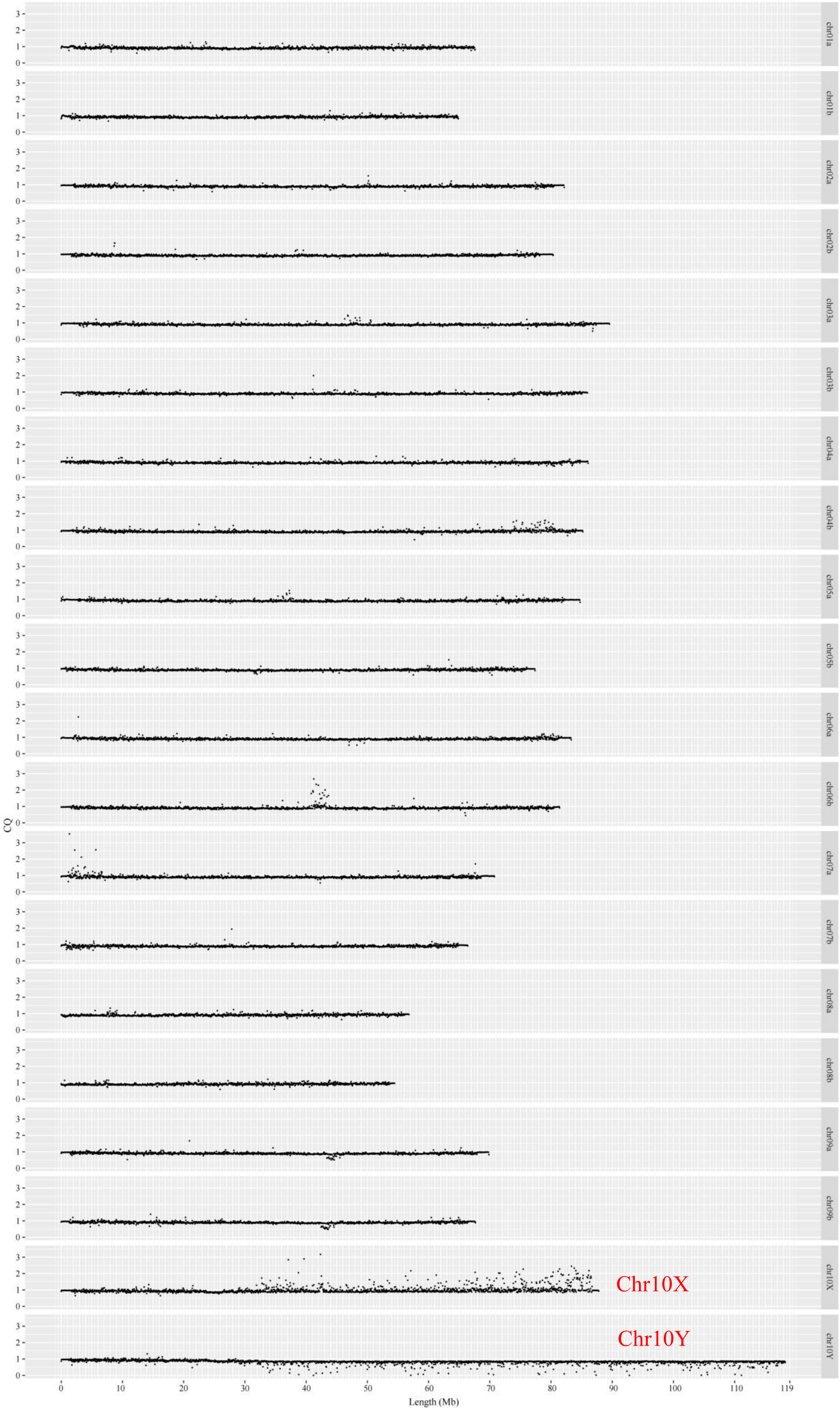

### Figure S6

$F_{ST}$ values between the sexes for 100-kb overlapping windows of the *H. lupulus* haplotype *a* in 10-kb windows, for all chromosomes.

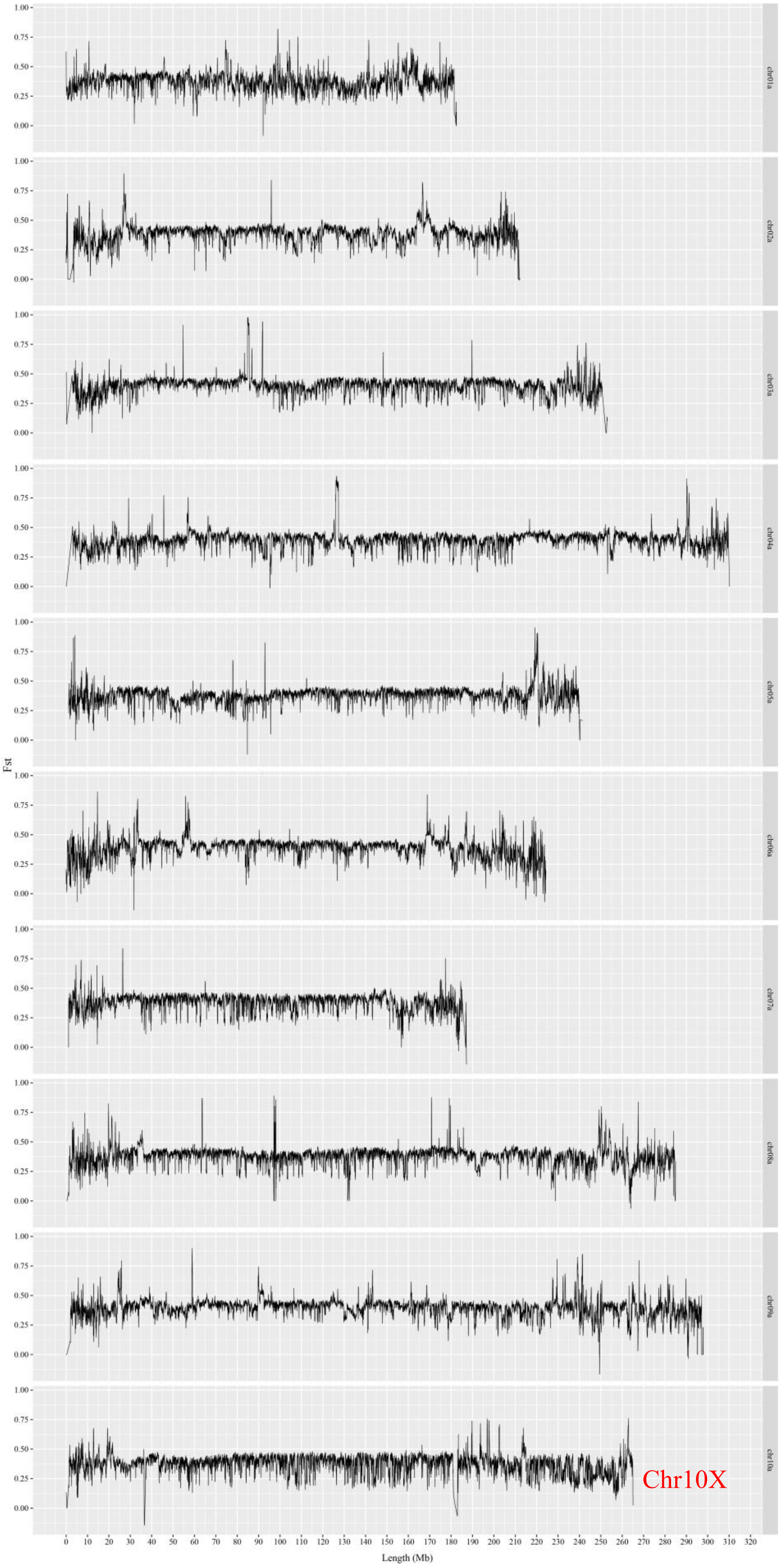

### Figure S7

$F_{ST}$ values between the sexes for 100-kb overlapping windows of the *H. lupulus* haplotype *b* in 10-kb windows, for all chromosomes.

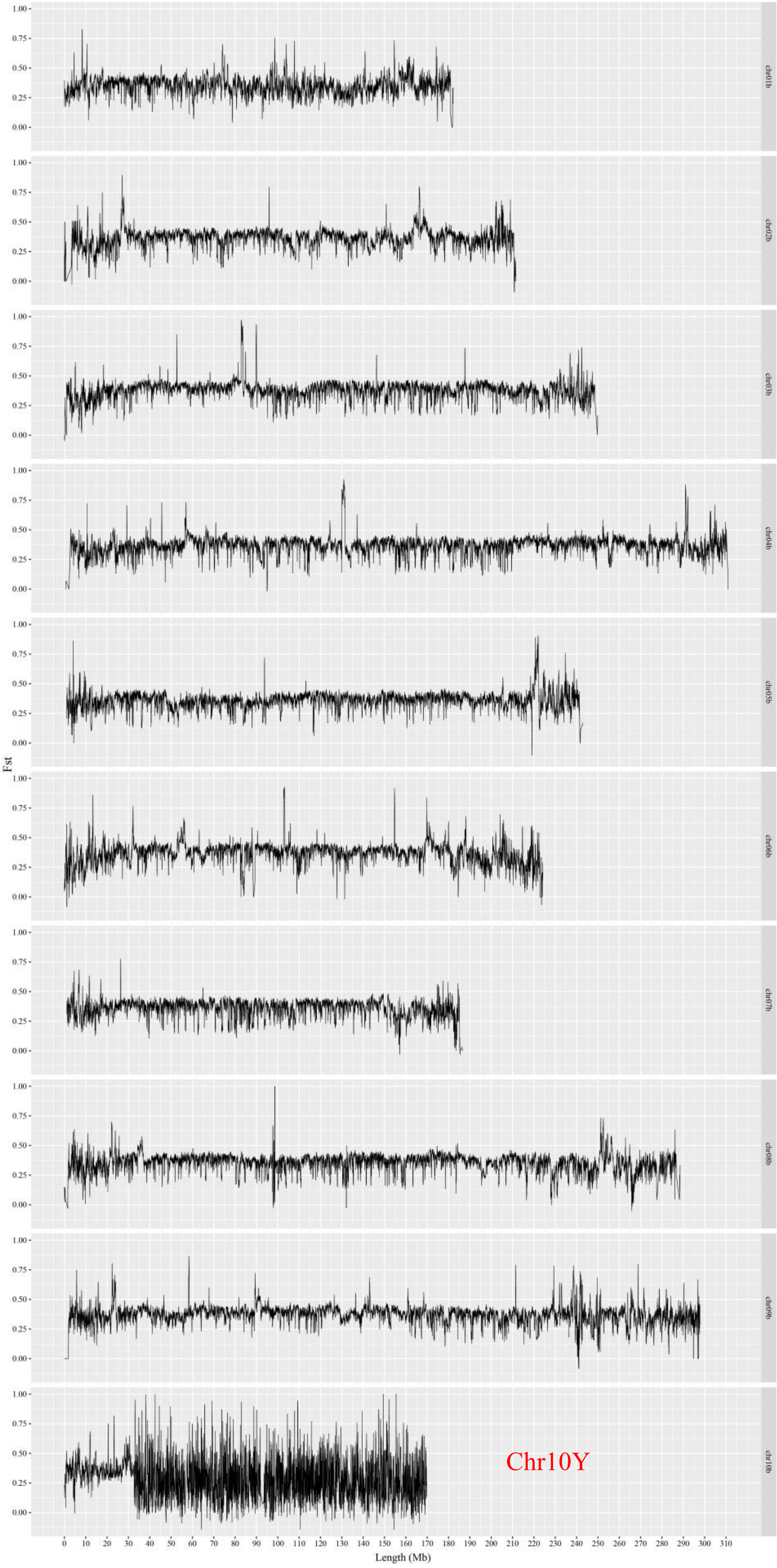

### Figure S8

Chromosome quotients (CQ) in 50-kb nonoverlapping windows of *H. lupulus*.

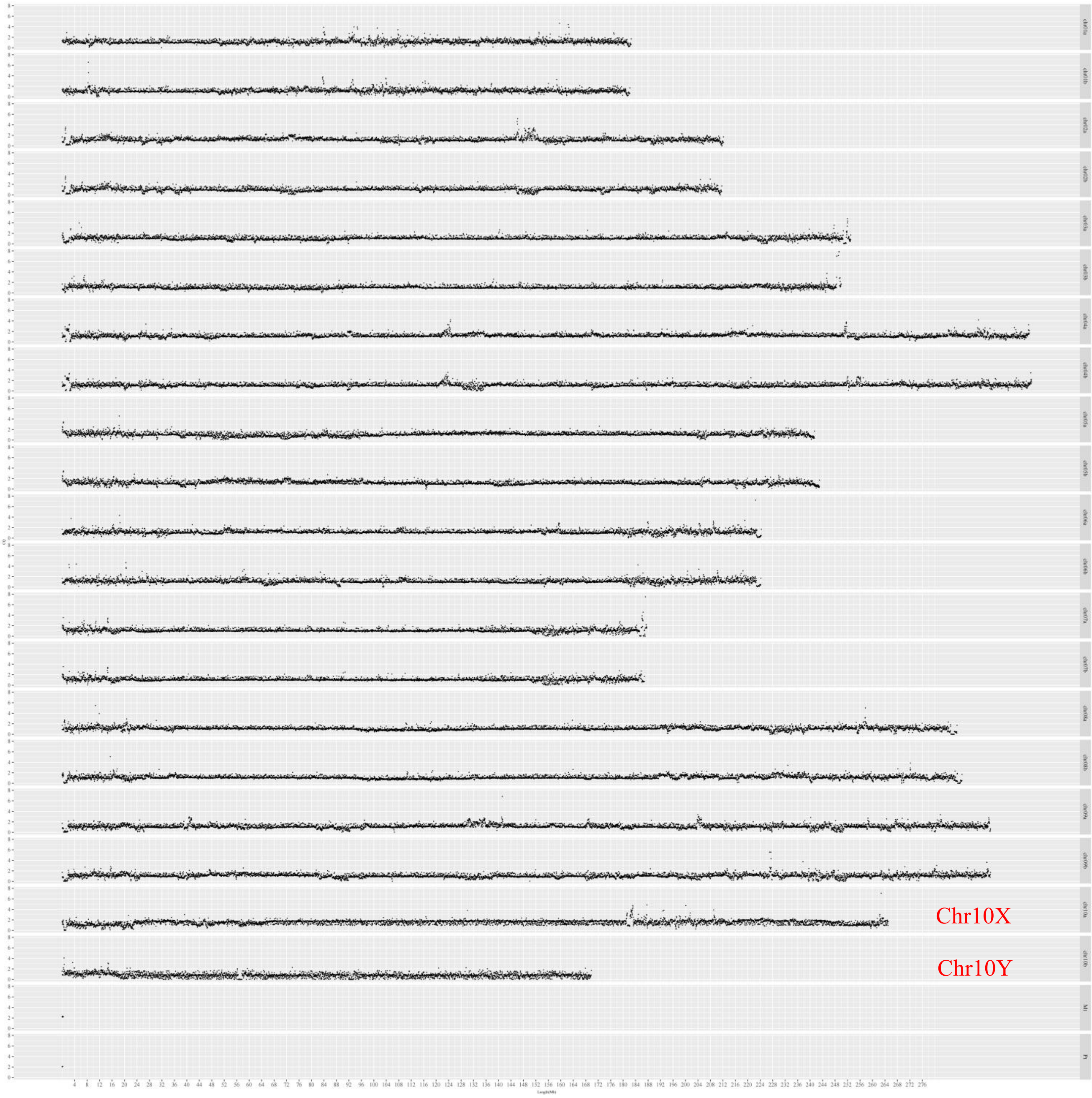

### Figure S9

Synteny analysis of chr04 and chr10X in *H. lupulus*, chr10X in *C. sativa*, and chr01, chr08, and chr10 in *T. cannabina*. On *C. sativa* chr10X, the fusion- and old-PARs are marked with yellow blocks, while the SLR (sex-linked region) is indicated by a blue block. Black triangles indicate the positions of pericentromeric regions inferred in Figure S10.

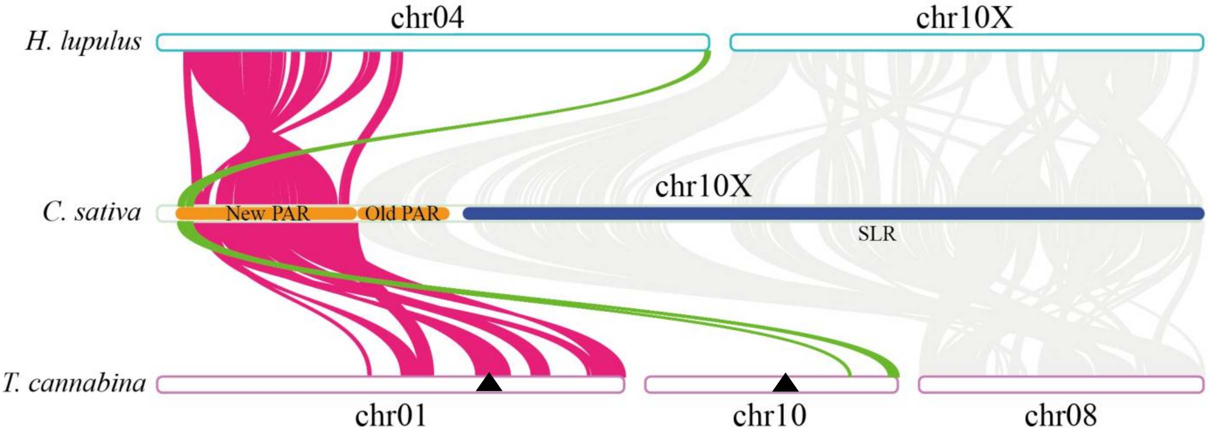

### Figure S10

Inference of pericentromeric regions in *T. cannabina* chr01 and chr10. Pericentromeric regions (inferred by high TE density) are highlighted with red boxes. The pink bar indicates regions syntenic with the *C. sativa* chr10X.

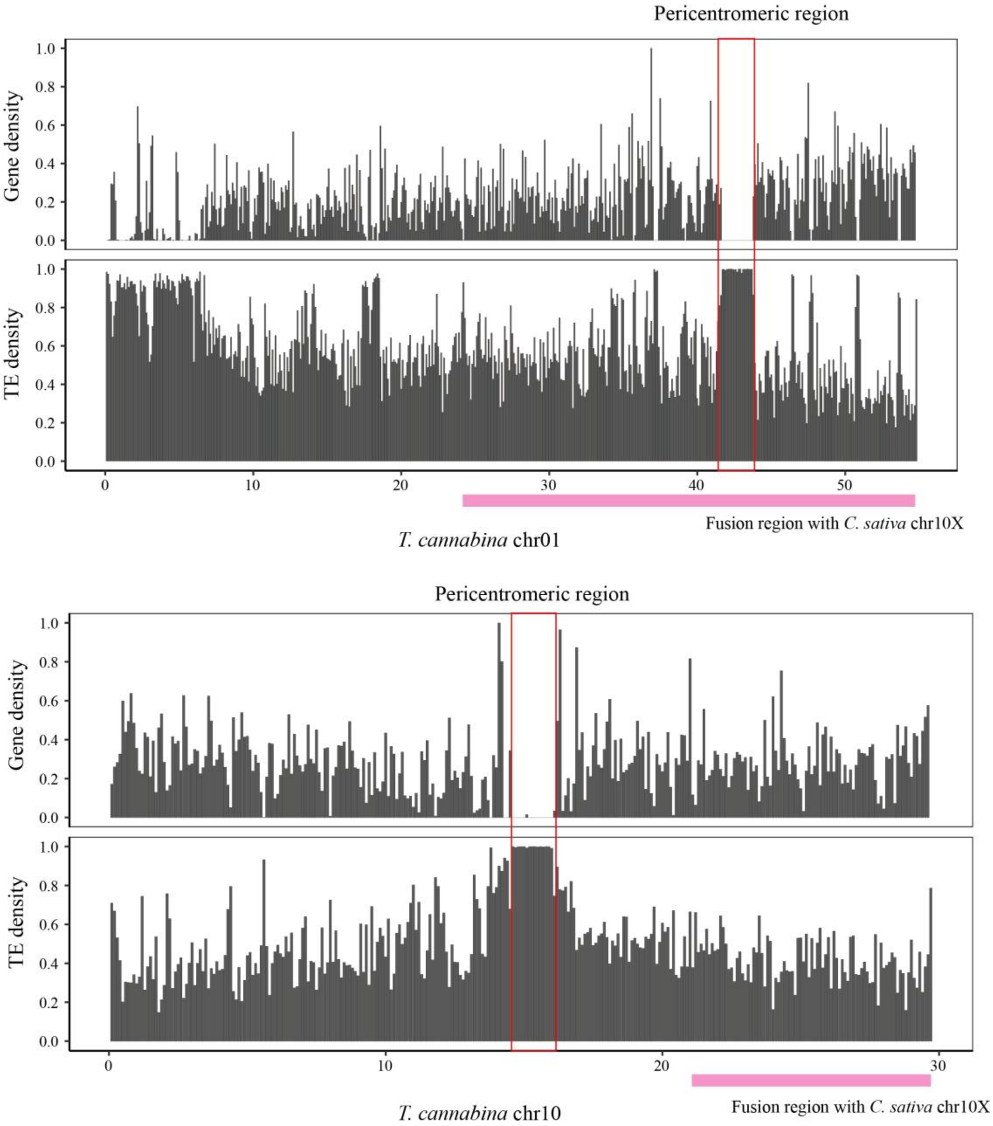

### Figure S11

Synteny analysis of the chr10X and chr10Y assemblies of *C. sativa* and *H. lupulus*. Grey lines indicate syntenic gene regions. Both species exhibit high gene density and conserved synteny at the left-hand PARs and, to a lesser extent, the right-hand distal regions. The intervening segments, characterized by low gene density and reduced synteny, correspond to the ancestral S0 stratum. Younger strata between the PAR and S0 appear to have evolved independently via species-specific Y-inversions. In hemp, the inversion (red lines, InvC) is restricted to the Y chromosome, as evidenced by its synteny with both hop sex chromosomes. Similarly, the hop inversion (green lines, InvH) is Y-specific. While a small subset of gene pairs is shared between these respective inversions (blue line), the hop region has undergone significant expansion compared to hemp. S1C and S1H represent the younger evolutionary strata in the hemp and hop, respectively.

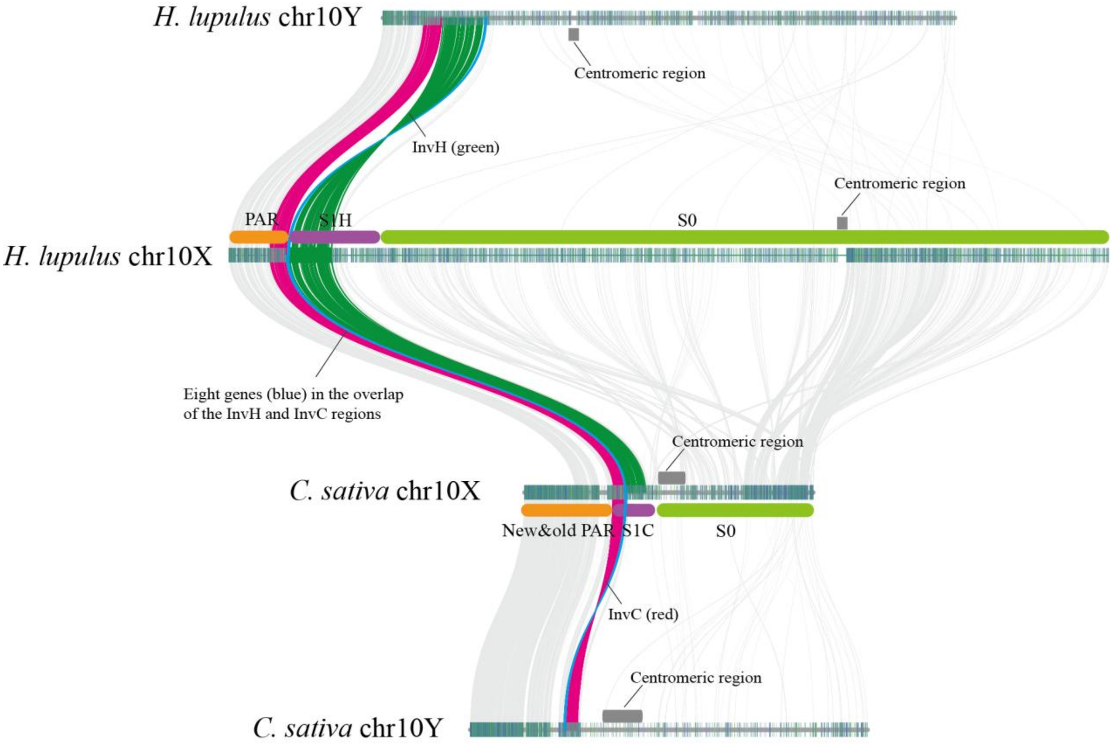

### Figure S12

Full *Ks* distribution corresponding to Fig. 4a and b. While the main text focuses on a trimmed dataset to highlight central trends, this figure presents the untrimmed data to illustrate the complete distribution and variability.

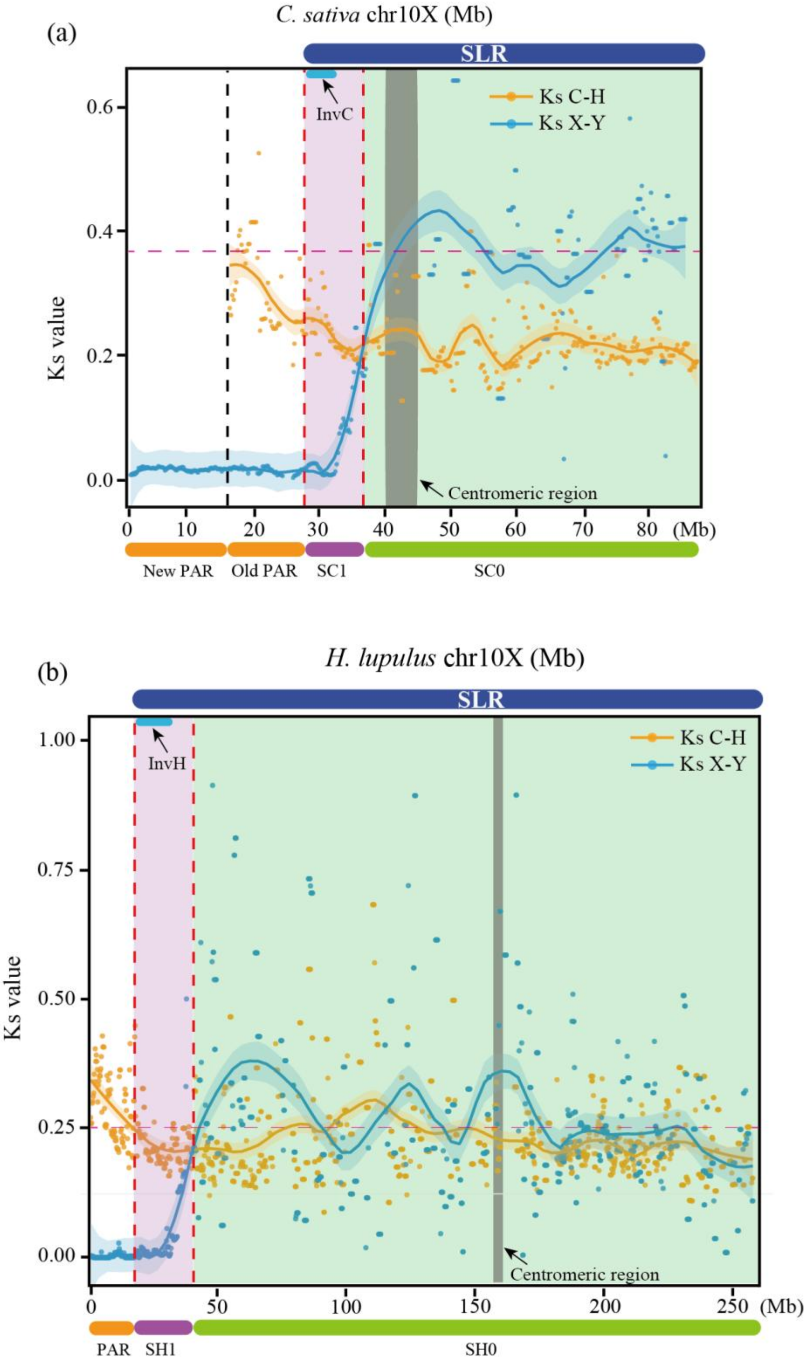

### Figure S13

Prediction of the centromeric region of the *C. sativa* sex chromosomes. (a) Densities of genes, TEs, and LTR-Gypsy and LTR-Copia elements in *C. sativa*. The region devoid of genes in the X assembly is inferred to be the centromeric region. (b) The karyotype based on Divashuk et al., 2014 is consistent with the analysis in (a).

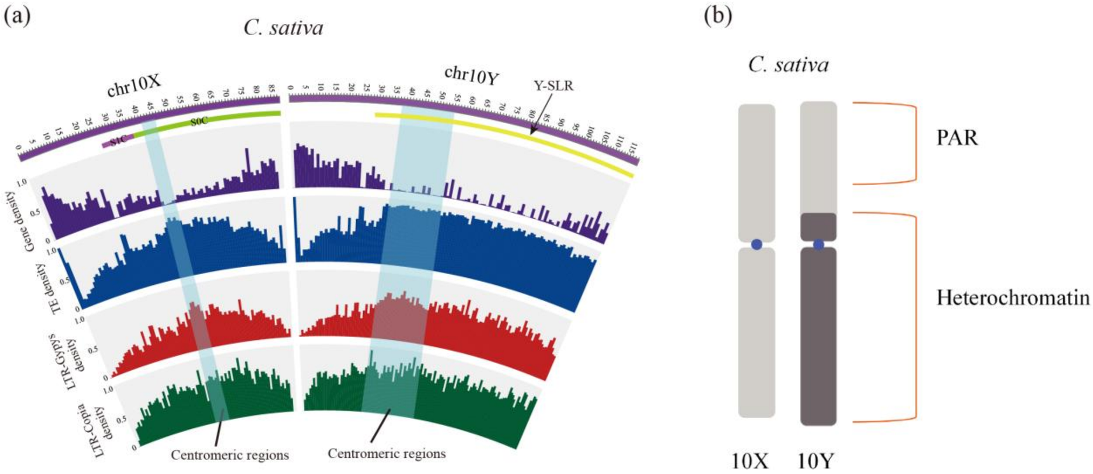

### Figure S14

Centromere positions identified based on the centromeric sequences SaazCRM1 and HuluTR120 on *H. lupulus* X and Y chromosomes.

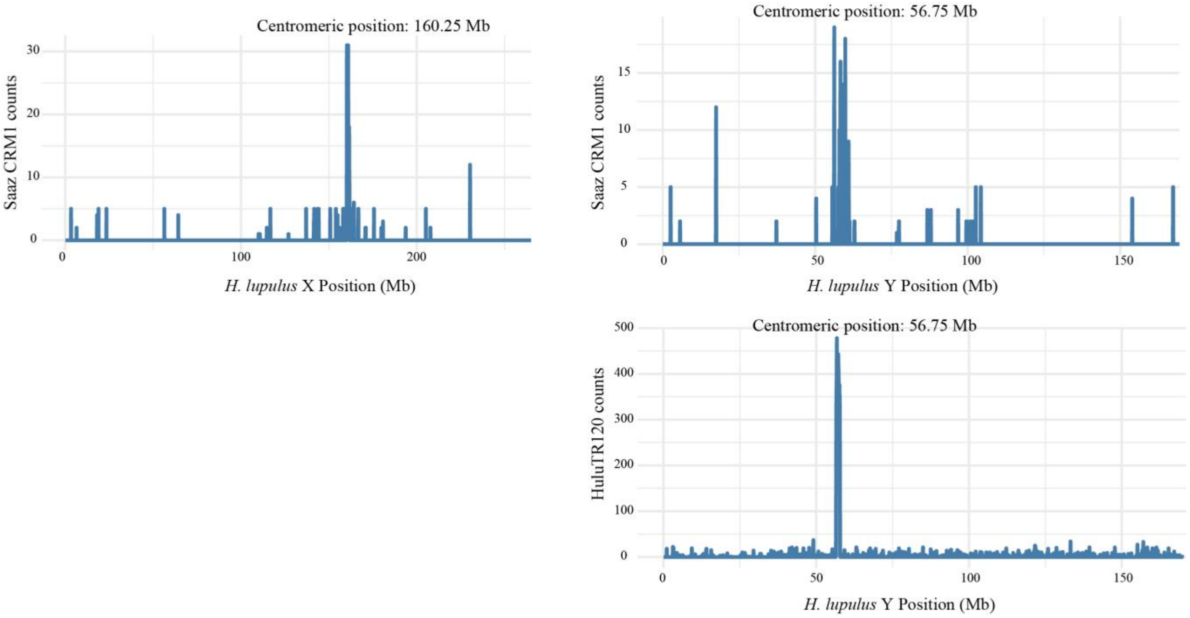

### Figure S15

Density of different TE types on sex chromosomes in *C. sativa* (a) and *H. lupulus* (b). The two evolutionary strata are displayed with distinct colored boxes on the 10X chromosomes of each species.

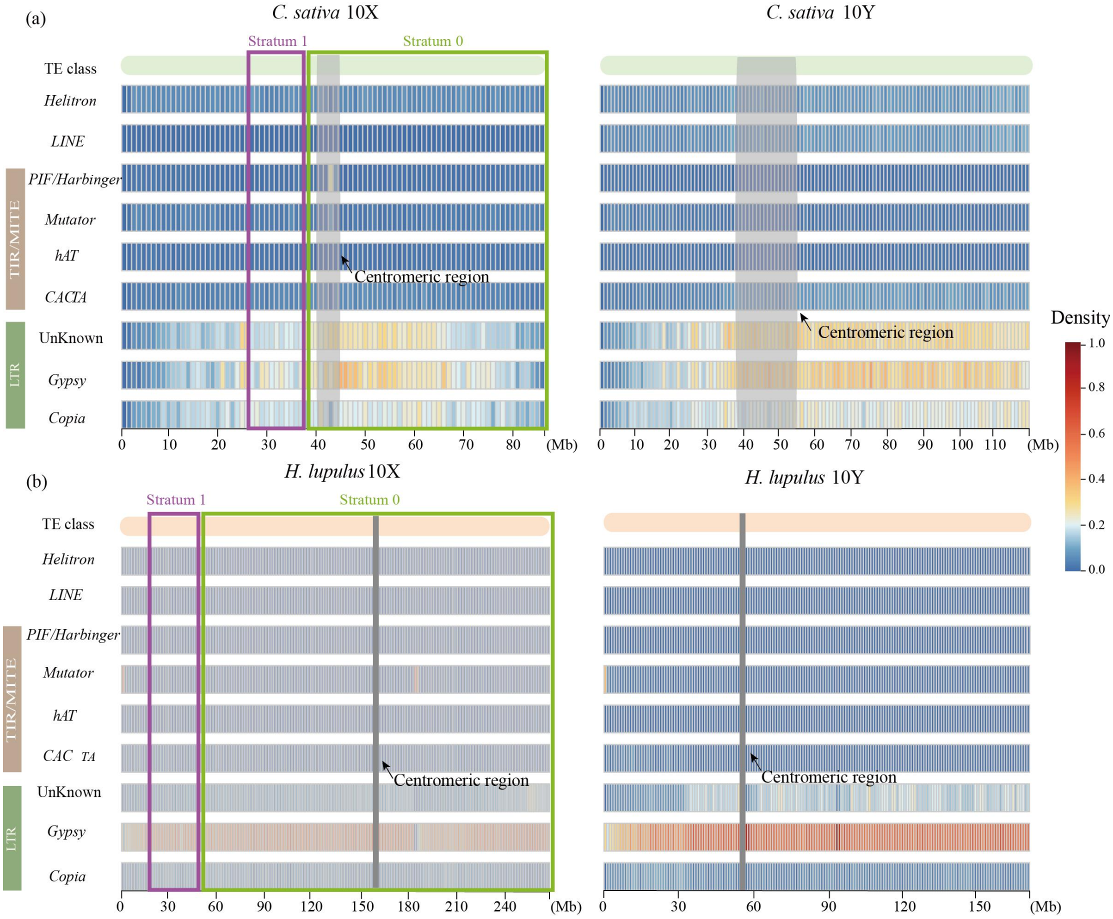

### Figure S16

Divergence of *TM8*, *EXER*, *ACS*, *REM16*, and *KAN4* in *C. sativa*, *H. lupulus* and *T. cannabina.* (a) Alignment of *TM8*, *EXER*, *ACS*, *REM16*, and *KAN4* CDS sequences across the three species; (b) *Ka*, *Ks*, and *Ka/Ks* analyses between the different species. Error bars of *TM8 Ks* are truncated at zero. The large standard errors, exceeding the corresponding means, are attributed to *Ks* saturation.

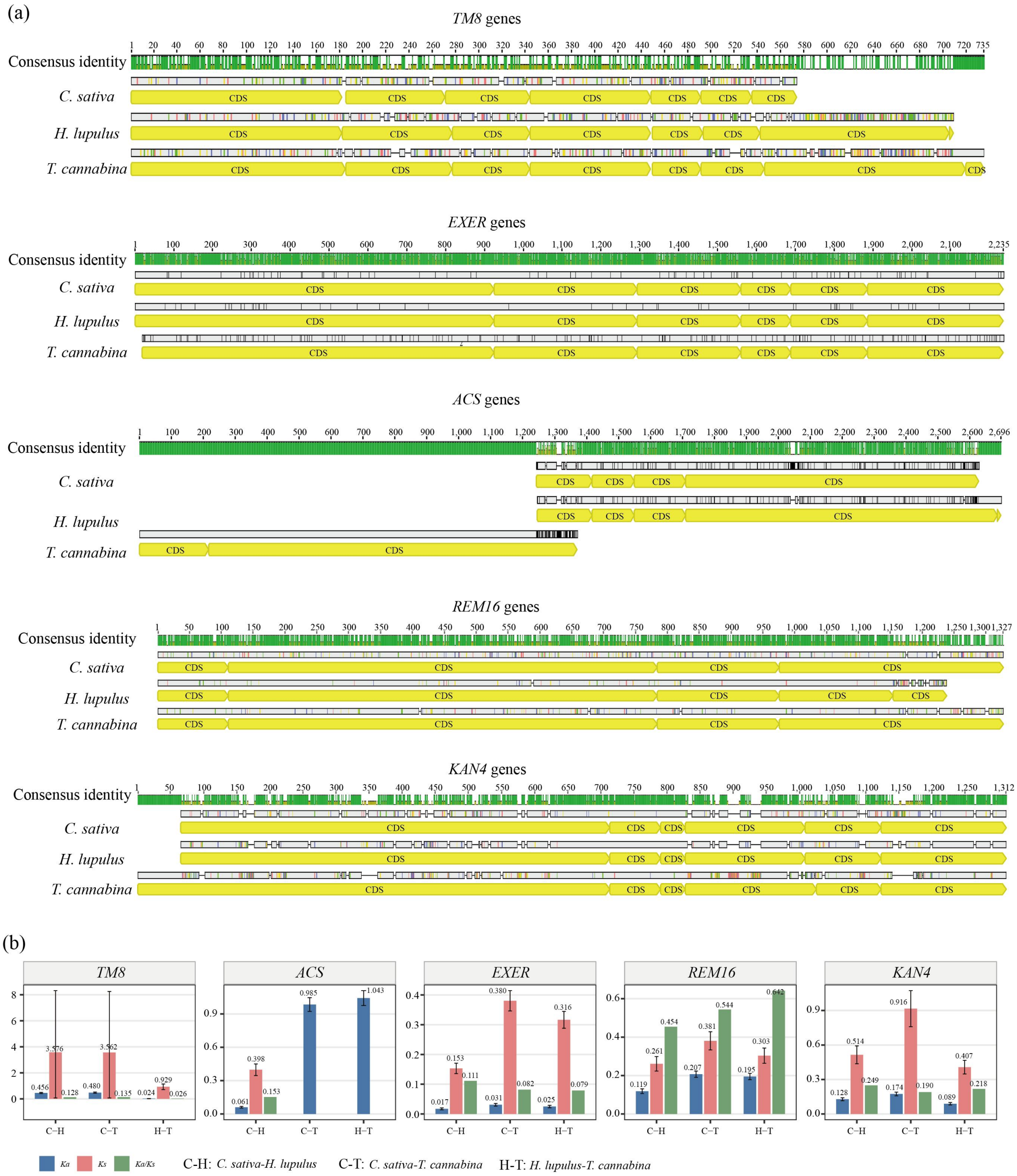

### Figure S17

Comparative analysis of the *TM8* protein-coding sequence domains in *C. sativa* and *H. lupulus*.

*C. sativa TM8* protein-coding sequence domain

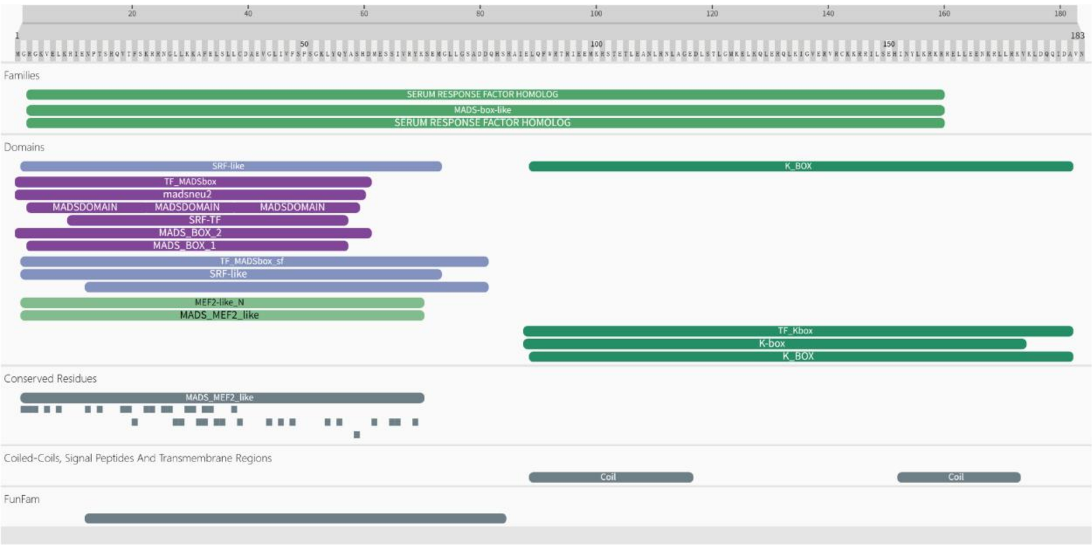


*H. lupulus TM8* protein-coding sequence domain

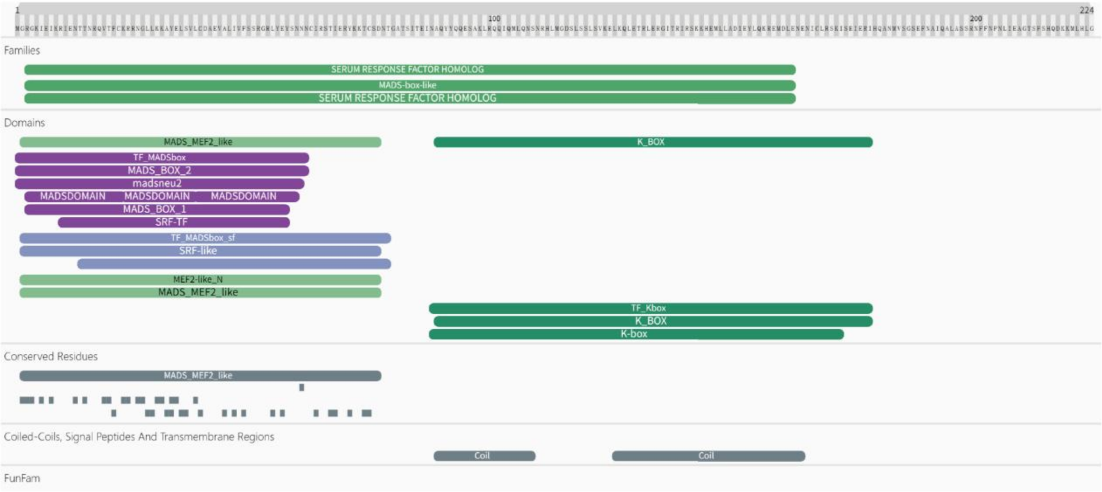
